# T-cell inflammation promotes malignant transition in colon precancer

**DOI:** 10.64898/2026.12.16.774588

**Authors:** Yihan Qin, Alexander Cicala, Nischal Bhandari, Daniel Zhang, Nikita Persaud, Emma Arboleda, Zakeria Aminzada, Colin McLaughlin, Sebastian Adam Dziadowicz, Song Han, Jake Haddad, John ReyMartin, Carter Alzamora, Onur Eskiocak, Ravinder K. Bahia, Sean-Luc Shanahan, Longling Silvia Shui, Jialin Zhang, Larissa M. N. de Almeida, Alex W. Liu, Santiago Naranjo, Claire Regan, Jonathan Preall, Tuomas Tammela, Rodrigo Romero, Zhen Zhao, Sepideh Gholami, Semir Beyaz, Alessandro Vasciaveo, Peter Maxwell Kienitz Westcott

## Abstract

Most colorectal adenomas remain benign despite acquiring oncogenic mutations associated with cancer, suggesting that additional factors govern their progression to malignancy. To define these, we combined spatial profiling of human colon intramucosal carcinomas with new mouse models of stepwise colorectal cancer progression. Early malignant lesions in both species were proinflammatory and enriched for regenerative epithelial programs. Remarkably, activation of oncogenic *Kras* within rare cells of established adenomas reduced clonal fitness despite priming regenerative programs, whereas CD4 T-cell-driven inflammation rescued this fitness deficit and enabled malignant transformation. Tumor-intrinsic disruption of the receptor for IFNγ, a canonical T-cell effector cytokine, impaired expansion of progression-associated mutant clones and reduced their expression of regenerative epithelial markers in vivo. These findings establish a mechanism of inflammatory clonal selection by which T-cell inflammation licenses the oncogenicity of mutant *Kras* and promotes malignant transition in colon precancer.

## INTRODUCTION

Benign-to-malignant transition is a pivotal evolutionary bottleneck during which genetically distinct tumor cell populations compete for dominance within otherwise normal and precancerous tissues. While this process is driven by the sequential accumulation of oncogenic alterations^1–3^, the selective advantage conferred by these mutations is ultimately realized within the context of the surrounding tissue. Indeed, driver mutations associated with invasive cancer are found in histologically normal tissues^4–6^ and benign lesions^2,7–9^, demonstrating that genotype alone does not determine malignant fate. How oncogenic mutations interact with local tissue environments to shape the fate of premalignant clones remains poorly understood and represents a fundamental challenge in cancer biology.

Colorectal cancer (CRC) is archetypal of multistep tumorigenesis, with defined oncogenic alterations acquired stepwise along the adenoma-to-carcinoma sequence^1–3^. Chronic intestinal inflammation and environmental exposures that perturb tissue homeostasis increase CRC risk^10–14^, further implicating tissue context in malignant progression. However, existing CRC models typically introduce cooperating driver mutations simultaneously^15^, collapsing stepwise clonal evolution into a single initiating event and obscuring the stage-specific interplay between mutations and tissue context during malignant transition.

We combined spatial profiling of human intramucosal carcinoma, the earliest histological stage of malignancy in the colon, with new mouse models that recapitulate stepwise acquisition of driver mutations, enabling the first systematic investigation of how sequentially acquired driver mutations shape benign-to-malignant transition. Across species, malignant transition was associated with localized adaptive immune activation and a regenerative epithelial state implicated in CRC progression and cellular plasticity^16–21^. Remarkably, stepwise activation of oncogenic *Kras* reduced clonal fitness and was insufficient to drive malignant progression, despite priming the regenerative state. While T-cell inflammation restrained adenoma formation, it unexpectedly promoted malignant transition, reversing the fitness deficit imposed by oncogenic *Kras* and licensing its malignant potential. These findings reveal a new mechanism of cooperativity between oncogenic *Kras* and T-cell inflammation. More broadly, they establish that the heightened adaptive immune activity associated with early malignancy can promote, rather than constrain, disease progression.

## RESULTS

To define the mutational, transcriptional, and microenvironmental changes associated with benign-to-malignant transition in the colon, we performed targeted sequencing (MSK-IMPACT, *n* = 12), spatial transcriptomics (10x Visium HD, *n* = 4), and cyclic immunofluorescence (IF, *n* = 12) on formalin-fixed, paraffin-embedded human colon polyps containing pathologist-defined regions of low-grade dysplasia (LGD), high-grade dysplasia (HGD), and intramucosal carcinoma (IMC) **(Fig. 1a)**. The mutational landscape of these specimens closely recapitulated that of human microsatellite-stable CRC, with *APC*, *KRAS*, and *TP53* altered at frequencies comparable to those reported previously^22,23^ **(Fig. 1a-b)**. One specimen harbored two clonal mutations in *MLH1* and the highest burden of putative driver mutations, consistent with mismatch repair deficiency.

**Figure 1.**
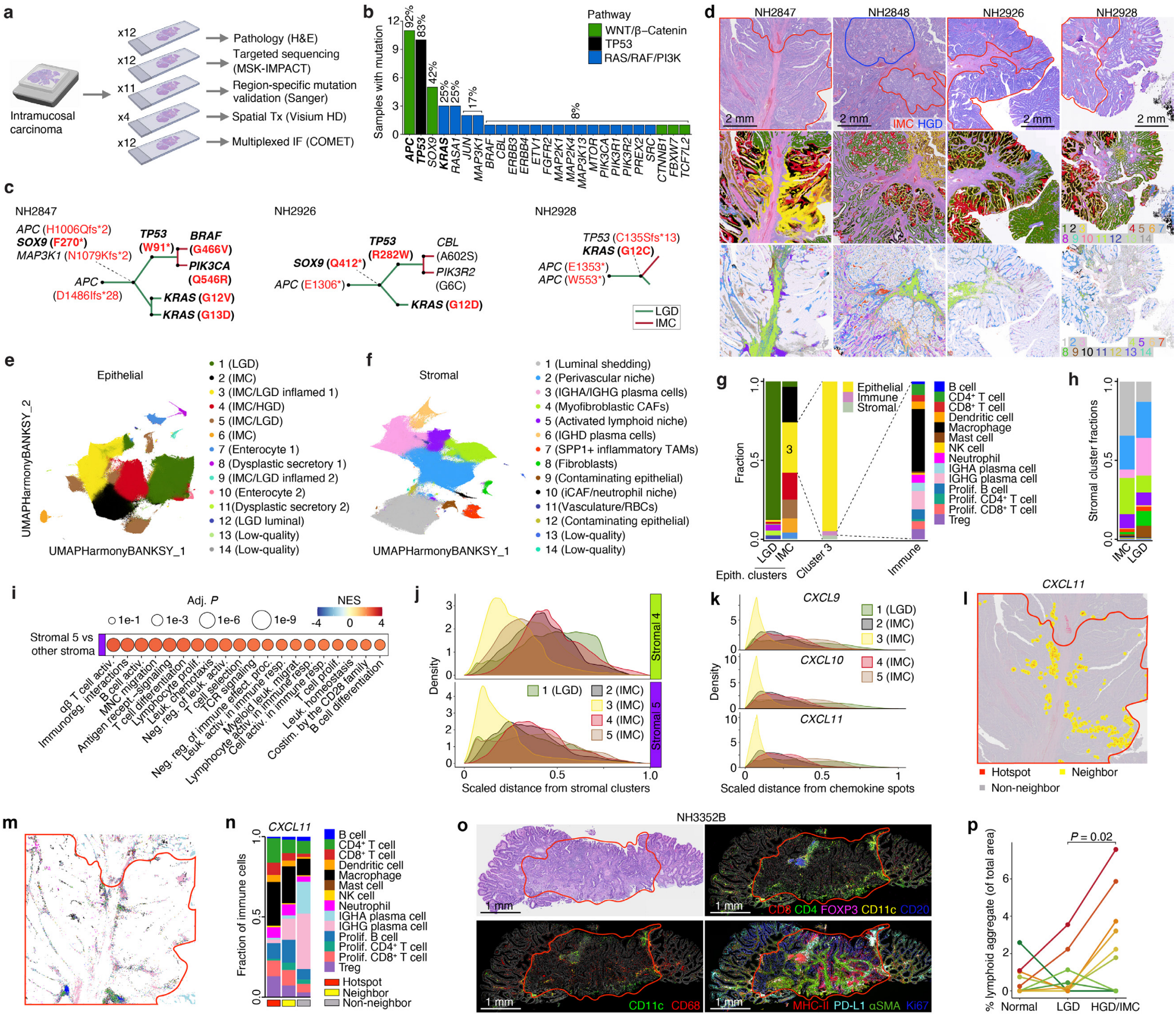
Human intramucosal carcinoma exhibits localized adaptive immune activation. **a**, Human intramucosal carcinoma (IMC) study design. **b**, Key mutated cancer driver genes identified in IMC specimens by targeted sequencing (MSK-IMPACT). **c**, Predicted clonal relationships between driver mutations based on MSK-IMPACT and region-specific Sanger sequencing of IMC specimens. **d-f**, Visium HD of IMC specimens showing H&E (top) and spatially resolved epithelial- (middle) and stromal-specific (bottom) clusters **(d)**, and harmonized Uniform Manifold Approximation and Projections (UMAP) of epithelial **(e)** and stromal **(f)** clusters. In (d), red outline = IMC, blue outline = high-grade dysplasia (HGD). **g-h**, Proportions of epithelial **(g)** and stromal **(h)** clusters within (and immediately proximal to, for stromal) IMC and LGD in specimen NH2847, with deconvolution of epithelial cluster 3 into broad and immune-specific cell types (g). **i**, Enrichment of selected inflammatory gene sets in stromal cluster 5. **j-k**, Density distributions of scaled distances from indicated stromal cluster **(j)** and chemokine-expressing **(k)** spots to nearest epithelial cluster spots in NH2847. **l-n**, Spatial distribution of *CXCL11*-expressing hotspots **(l)**, immune cell classifications of individual Visium HD spots **(m)**, and proportions of immune cells within *CXCL11*-expressing hotspots, neighboring regions, and non-neighboring regions **(n)** in NH2847. **o-p**, Representative H&E and IF of immune and stromal populations in specimen NH3352B, showing IMC (red outline) and a central lymphoid aggregate **(o)**, and total lymphoid aggregate area in specimen-matched normal, LGD, and HGD/IMC regions across IF-evaluable specimens (*n* = 9) **(p)**. *P* value: paired Student’s t-test.

To investigate the genetic architecture of malignant progression, key mutations were validated by Sanger sequencing of microdissected normal, LGD, HGD, and IMC compartments of the same polyps, enabling construction of simple phylogenetic trees based on region-specific mutation calls and variant allele fractions **(Fig. 1c, Supp. Fig. 1a**; see Methods). Consistent with the conventional adenoma-to-carcinoma sequence^1,2,22^, *APC* mutations were the most frequent clonal event (8/12). *TP53* mutations were also commonly clonal (5/12) and, in several cases, appeared to precede *APC* mutation (3/12), highlighting variability in the temporal order of this key carcinoma-associated event. Although only three polyps harbored *KRAS* mutations, two contained distinct *KRAS*-mutant branches that lacked *TP53* alterations and remained LGD **(Fig. 1c)**. One polyp contained two independent *KRAS* (*G12V* and *G13D*) mutant LGD branches together with a genetically distinct IMC branch harboring a *TP53* mutation and two bona fide MAPK pathway-activating mutations (*BRAF* G466V and *PIK3CA* Q546R) **(Fig. 1c, Supp. Fig. 1b)**, illustrating that stepwise progression can proceed through genetically distinct evolutionary trajectories within the same lesion.

Collectively, these analyses establish that our IMC cohort recapitulates the genetic and evolutionary features of the conventional adenoma-to-carcinoma sequence that underlies most human CRC, providing a foundation for studying the molecular and microenvironmental events that define the earliest stage of malignant progression.

### Adaptive inflammation in early malignancy

To identify the transcriptional programs associated with benign-to-malignant transition in human CRC, we harmonized Visium HD datasets across specimens and performed unbiased spatial clustering using BANKSY^24^ **(Fig. 1d-f, Supp. Fig. 1c-f)**. Epithelial clustering identified one dominant LGD-associated cluster (c1) and five dominant IMC- and HGD-associated clusters (c2-c6) **(Fig. 1d-g)**—two almost entirely restricted to IMC (c2, c6), one to IMC and HGD (c4), and two predominantly associated with IMC but also localized to regions of LGD (c3, c5), potentially representing LGD-to-IMC transitional states. Among these, c3 localized to regions of mixed epithelial-stromal histology and along stromal borders of epithelial nests, was enriched for stromal genes (*APOE*, *SPARC*, *COL4A1*) and inflammatory chemokines (*CXCL9*, *CXCL10*, *CXCL11*) **(Supp. Fig. 1e)**, and contained a small fraction of stromal and immune cells by cell-type deconvolution **(Fig. 1g, Supp. Fig. 1g)**.

Stromal clustering similarly identified two populations selectively enriched in IMC, corresponding to myofibroblastic cancer-associated fibroblasts (myCAFs, c4) and lymphoid aggregates (c5) **(Fig. 1d,f,h, Supp. Fig. 1f,h-i)** enriched for gene programs of T- and B-cell activation **(Fig. 1i)**. These stromal clusters localized more proximally to IMC than LGD clusters **(Fig. 1j, Supp. Fig. 1j)**, revealing a close spatial association between early carcinoma and activated adaptive immune and fibrotic niches. To determine whether these niches reflected localized inflammatory signaling, we examined the distributions of significantly spatially variable secreted factors **(Supp. Fig. 2a)**. This revealed IMC-specific spatial enrichment of the interferon gamma (IFNγ)-inducible CXCR3 ligands *CXCL9*, *CXCL10*, and *CXCL11* **(Fig. 1k-l, Supp. Fig. 2b-c)**, which recruit activated T cells. Using a published human CRC single-cell RNA-sequencing (scRNA-seq) dataset as a reference^25^, we classified immune cell populations within the Visium HD data and quantified their abundance in chemokine hotspots and surrounding tissue (see Methods). Hotspots and tissue immediately neighboring them were enriched for CD4 T cells, CD8 T cells, dendritic cells, and proliferating B cells, which are associated with lymphoid follicle formation **(Fig. 1l-n, Supp. Fig. 2c-d)**. IMC regions additionally exhibited a plasma cell switch from mucosal (*IGHA*) to humoral (*IGHG*) immunity **(Supp. Fig. 2e-g)**, consistent with broad adaptive immune activation.

**Figure 2.**
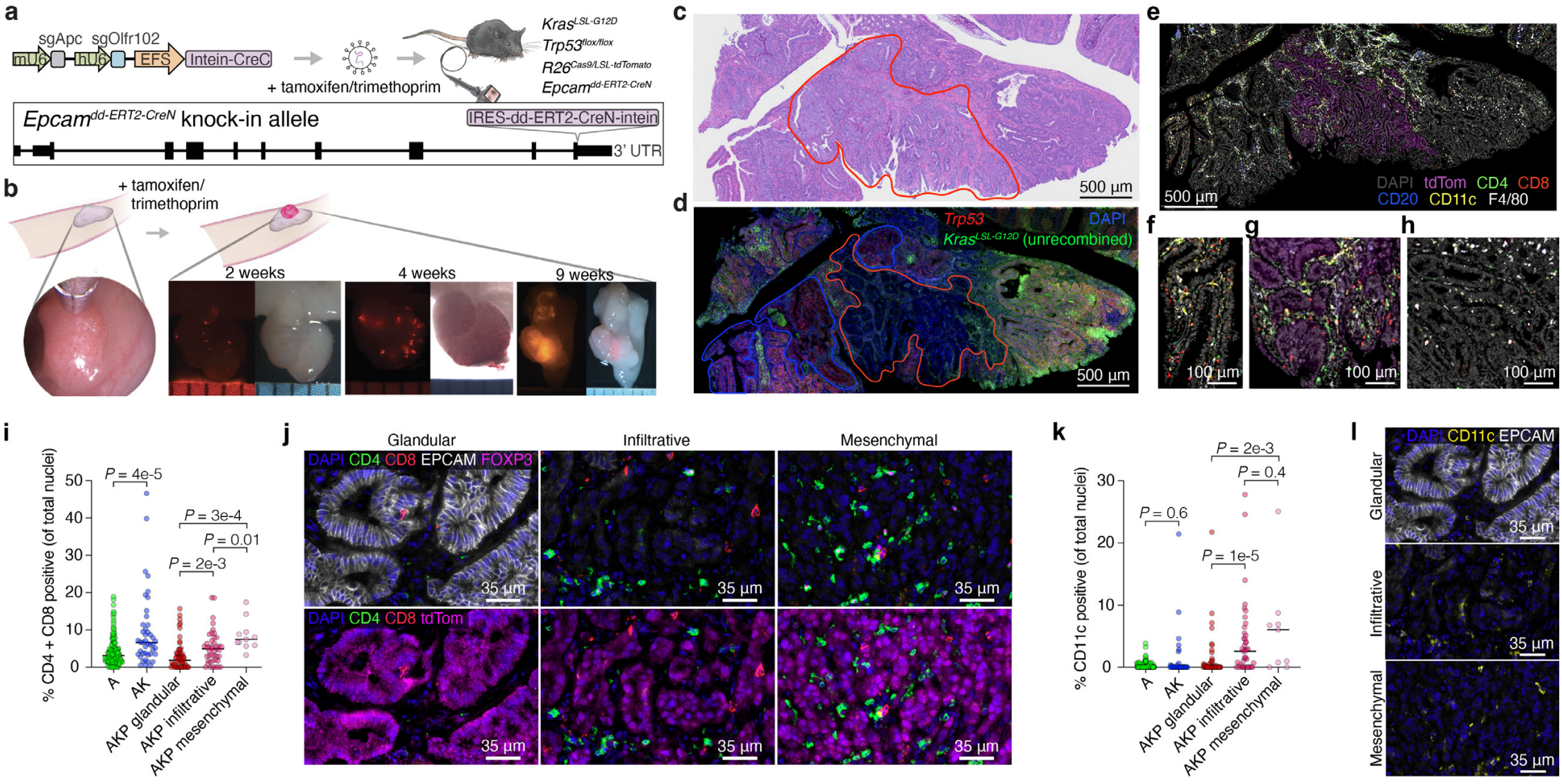
Modeling colon cancer stepwise progression. **a**, Schematic of the “AtoKP” autochthonous mouse model employing in vivo CRISPR-Cas9 and split Cre-recombinase, with sgRNA and CreC delivered into the colon via the initiating lentivirus and inducible dd-ERT2-CreN knocked into the *Epcam* locus. **b**, Representative endoscope image of an AtoKP polyp prior to recombination (left) and stereoscope images of polyps after recombination (red fluorescence and brightfield). Ruler in mm. **c-h**, H&E (red outline = IMC) **(c)**, RNA ISH (blue outline = AK, red outline = AKP) **(d)**, and IF **(e-h)** of a representative AtoKP polyp with IMC, with regions of pure AK **(f)**, AKP **(g)**, and A **(h)** genotypes. **i-l**, Quantification of T cell **(i)** and antigen-presenting cell (Cd11c^+^) **(k)** infiltration across genotype-specific regions of AtoKP polyps, with representative IF images of AKP glandular, infiltrative, and mesenchymal histologies **(j, l)**. Points represent individual regions across five AtoKP polyps: 142 A, 43 AK, 59 AKP glandular, 43 AKP infiltrative, and 9 AKP mesenchymal regions. *P* values: Wilcoxon rank-sum test.

Orthogonal validation by cyclic IF confirmed extensive infiltration of T cells and antigen-presenting cells within IMC together with a significant increase in organized lymphoid aggregates, defined by B-cell follicles, CD4 T cells, CD8 T cells, and antigen-presenting cells **(Fig. 1o-p, Supp. Fig. 2h)**. Interestingly, some IMC and HGD regions also showed epithelial expression of antigen-presentation markers (MHC-II, CD40) together with intraepithelial infiltration by activated (PD-1⁺) CD4 T cells, which was not observed in LGD regions **(Supp. Fig. 2i-j)**. Altogether, these findings identify localized adaptive immune activation as a defining feature of the earliest histologically malignant stage of human CRC.

### Modeling stepwise malignant evolution

To functionally interrogate mechanisms underlying benign-to-malignant transition, we sought to model this process in mice. However, few models recapitulate the stepwise acquisition of driver mutations characteristic of human CRC^15,26,27^, and none, to our knowledge, enable precise induction of mutations within rare cells of established polyps in immunocompetent mice. We therefore developed an autochthonous “AtoKP” model that temporally separates *Apc* knockout (*Apc^KO^*) from subsequent *Kras^G12D^* activation and *Trp53* knockout (*Trp53^KO^*). Focal *Apc^KO^* adenomas were initiated in the distal colon of mice expressing constitutive Cas9 (*R26^Cas^*^9^) by colonoscopy-guided submucosal delivery of lentivirus encoding an sgRNA targeting *Apc*, an approach we previously showed to be highly efficient at inducing colon adenomas^28^. To introduce subsequent mutations into rare cells within established adenomas, we developed an inducible split-Cre system in which the N-terminal half of Cre (CreN), fused to destabilization^29^ and estrogen receptor T2 domains, is expressed from the endogenous epithelial-specific *Epcam* locus (*Epcam^dd-ERT^*^2^*^−CreN^*), while the C-terminal half of Cre (CreC) is delivered by the adenoma-initiating lentivirus **(Fig. 2a)**. CreN and CreC undergo gp41-1 intein-mediated protein splicing to reconstitute functional Cre recombinase^30^, thereby restricting recombination spatially to adenomas and temporally via pharmacologic induction. Once established polyps were identified by colonoscopy 8-12 weeks after initiation, tamoxifen and trimethoprim were administered systemically to induce sparse recombination of *Kras^LSL-G12D^* and/or *Trp53^flox/flox^*, together with the *R26^LSL-tdTomato^* reporter **(Fig. 2b)**.

We next evaluated whether the AtoKP model recapitulates the genetic and histologic features of early human malignant progression. At 1-6 weeks post-induction, most recombined (tdTomato^+^) polyp cells showed detectable recombination of *Kras^LSL-G12D^* but not *Trp53^flox^* by RNA *in situ* hybridization (ISH), likely reflecting the lower recombination efficiency of the *Trp53^flox^* allele^31^ and the requirement for biallelic recombination. By 9-12 weeks, however, 6 of 14 animals with tdTomato^+^ regions had polyps with pathologist-confirmed foci of *Kras^G12D^; Trp53^KO^* (AKP) IMC (*n* = 4) or invasive carcinoma (*n* = 2) **(Fig. 2c, Supp. Fig. 3)**. All six polyps also contained *Kras^G12D^; Trp53^WT^* (AK) regions that remained low-grade, whereas *Kras^WT^; Trp53^KO^* (AP) regions were not detected **(Fig. 2c, Supp. Fig. 3)**. Together, these findings establish that the AtoKP model recapitulates the histologic progression from benign adenoma to IMC while capturing aspects of the branched clonal evolution characteristic of stepwise human CRC progression **(Fig. 1c, Supp. Fig. 1a)**. Furthermore, the induction of genetically distinct populations within the same polyp enabled us to directly compare sequential stages of mutational progression within a shared precancerous tissue environment.

**Figure 3.**
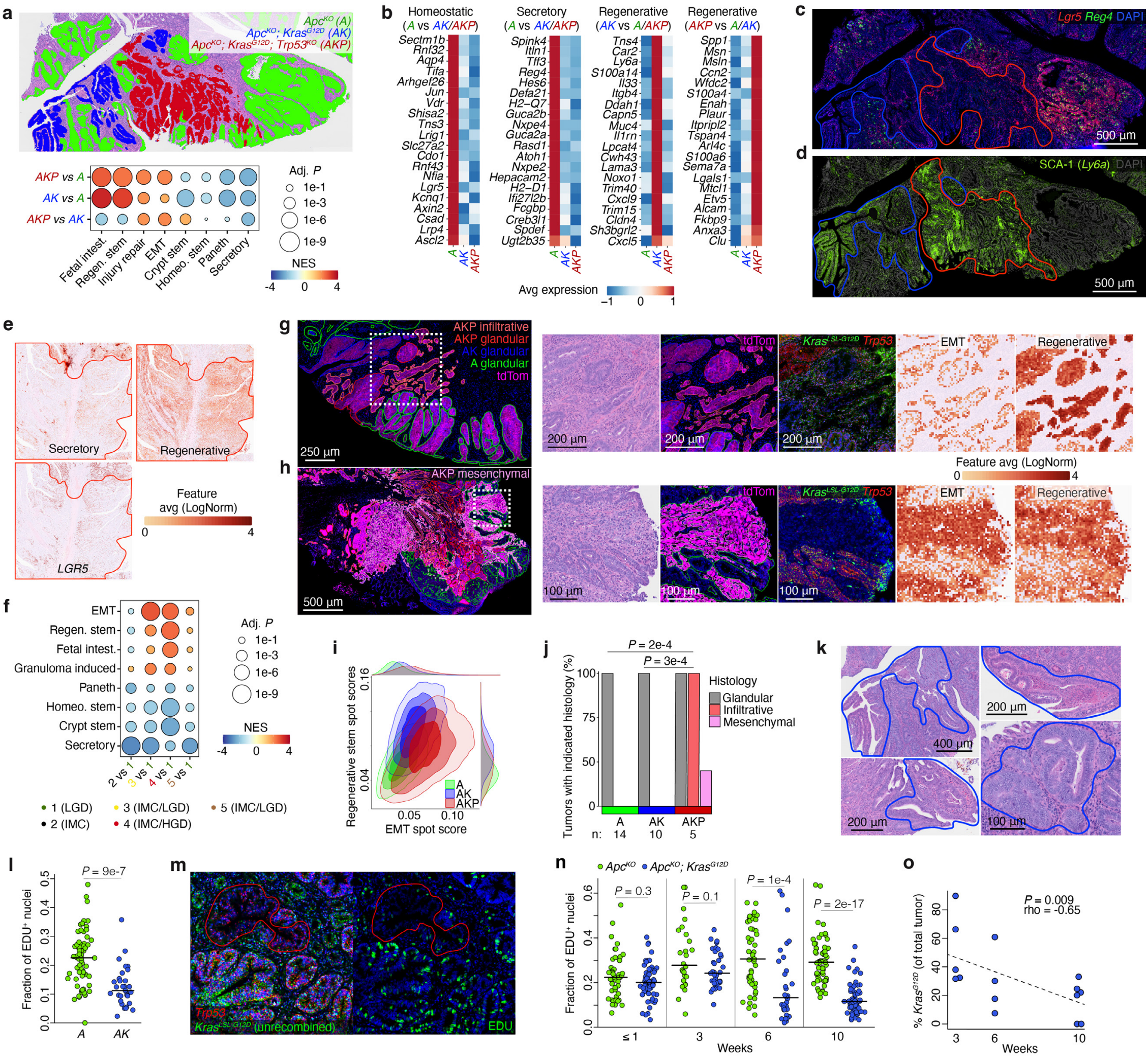
Oncogenic KRAS reduces clonal fitness despite priming regenerative reprogramming. **a**, Representative Visium HD spatial transcriptomic analysis of an AtoKP polyp with IMC, with epithelial regions annotated as A, AK and AKP based on unbiased transcriptional clustering and comparison with serial-section RNA ISH for *Kras^LSL-G12D^* and *Trp53^flox^* recombination (Fig. 2d), and gene set enrichment analysis (GSEA) for the indicated pairwise genotype comparisons and gene sets. **b**, Heatmaps of the top 20 differentially expressed genes within homeostatic stem cell, secretory and regenerative stem cell gene sets for each comparison in (a). **c-d**, Serial sections of the same AtoKP polyp showing RNA ISH for *Lgr5* and *Reg4* (**c**), and IF for SCA1 **(d)** (blue outline = AK; red outline = AKP). **e-f**, Visium HD analysis of a representative human polyp with IMC, showing spatial expression of deep crypt secretory cell genes (*REG4, SPINK4, DEFA5, DEFA6, RETNLB*), the homeostatic stem cell gene *LGR5*, and regenerative stem cell genes (*TACSTD2, MSLN, ANXA1, RBP1, AREG, EREG*) **(e)**, and GSEA of IMC versus LGD epithelial regions **(f)**. **g-h**, Representative AtoKP tumors with IMC **(g)** or adenocarcinoma **(h)**, showing A (LGD), AK (LGD), and glandular, infiltrative and mesenchymal-like AKP regions; tdTomato IF; H&E; RNA ISH; and Visium HD spatial expression of EMT-associated (*Vim, Twist1, Itgb5, Lrp1* and *Pcolce*) and regenerative (*Ly6a, Spp1, Clu, Anxa1* and *Msln*) genes. **i,** Density distributions of regenerative stem cell versus EMT UCell scores across epithelial Visium HD spots from A, AK and AKP regions of all AtoKP tumors (*n* = 5). **j**, Fractions of tumor area with glandular, infiltrative and mesenchymal-like histologies across A, AK and AKP regions of all AtoKP tumors. **k**, Representative H&E images of low-grade AK regions (blue outlines). **l-o**, Proliferation and abundance of A and AK regions in AtoKP tumors. Fraction of EDU^+^ nuclei in A and AK tumor regions across 8 polyps (72 A and 31 AK regions) from immune-competent AtoKP mice **(l)**; representative RNA ISH for *Kras^LSL-G12D^* and *Trp53^flox^* recombination and EDU IF (red outline = AK) **(m)**; fraction of EDU^+^ nuclei in A and AK regions across 18 polyps from continuously T-cell-depleted AtoKP mice at the indicated time points (≤1 week: 5 polyps, 46 A and 62 AK regions; 3 weeks: 4 polyps, 26 A and 35 AK regions; 6 weeks: 3 polyps, 49 A and 32 AK regions; 10 weeks: 6 polyps, 63 A and 67 AK regions) **(n)**; and percentage of tumor area occupied by AK regions in T-cell-depleted AtoKP mice over time **(o)**. *P* values: Wilcoxon rank-sum test (l,n); Spearman’s correlation (o).

To this end, we examined whether genetic and histologic progression in the AtoKP model is associated with adaptive immune activation like human IMC **(Fig. 1g-q, Supp. Fig. 1h-l, Supp. Fig. 2)**. Cyclic IF revealed prominent infiltration of CD4^+^ and CD8^+^ T cells **(Fig. 2i-j, Supp. Fig. 3)** and CD11c^+^ antigen-presenting cells **(Fig. 2k-l, Supp. Fig. 3)** within AK and AKP regions compared to adjacent A regions. We further stratified AKP regions according to histologic progression, as these regions showed heterogeneity encompassing LGD-like glands, infiltrative tumor regions characterized by irregular epithelial projections, tumor buds, and reduced EPCAM expression, and poorly differentiated mesenchymal-like regions with loss of EPCAM expression **(Fig. 2j)**. T-cell infiltration increased with histologic progression, with significantly increased CD4^+^ and CD8^+^ T cells in infiltrative and mesenchymal-like AKP regions compared with glandular AKP regions **(Fig. 2i-j)**. CD11c^+^ cell infiltration similarly showed a significant increase with AKP histologic progression **(Fig. 2k-l)**. Thus, our AtoKP model recapitulates features of the adaptive immune remodeling observed during early human malignant progression, with increasing T cell and antigen-presenting cell infiltration associated with both acquisition of progression-associated driver mutations and emergence of advanced histologic states.

### Oncogenic KRAS reduces clonal fitness

To define the transcriptional changes associated with malignant progression in the AtoKP model, we performed spatial transcriptomics (Visium HD) on five polyps with IMC (*n* = 3) and adenocarcinoma-in-adenoma (*n* = 2). Differential expression analysis of AK and AKP relative to A epithelial regions revealed significant enrichment of regenerative stem cell and injury repair programs and depletion of normal crypt homeostatic programs, including those of Lgr5^+^ stem cells and deep crypt secretory cells **(Fig. 3a-b, Supp. Fig. 4, Supp. Fig. 5a)**. These changes were validated by RNA ISH and IF for key markers of these programs **(Fig. 3c-d, Supp. Fig. 5b)**. Notably, regenerative reprogramming was most pronounced in AK regions, consistent with previous studies linking oncogenic *Kras* and MAPK signaling with regenerative reprogramming in colon tumors^17,32^. Analysis of our human Visium HD data similarly revealed enrichment of regenerative programs and depletion of homeostatic programs in IMC **(Fig. 3e-f, Supp. Fig. 5c)**, indicating that this reprogramming can precede submucosal invasion^19^.

**Figure 4.**
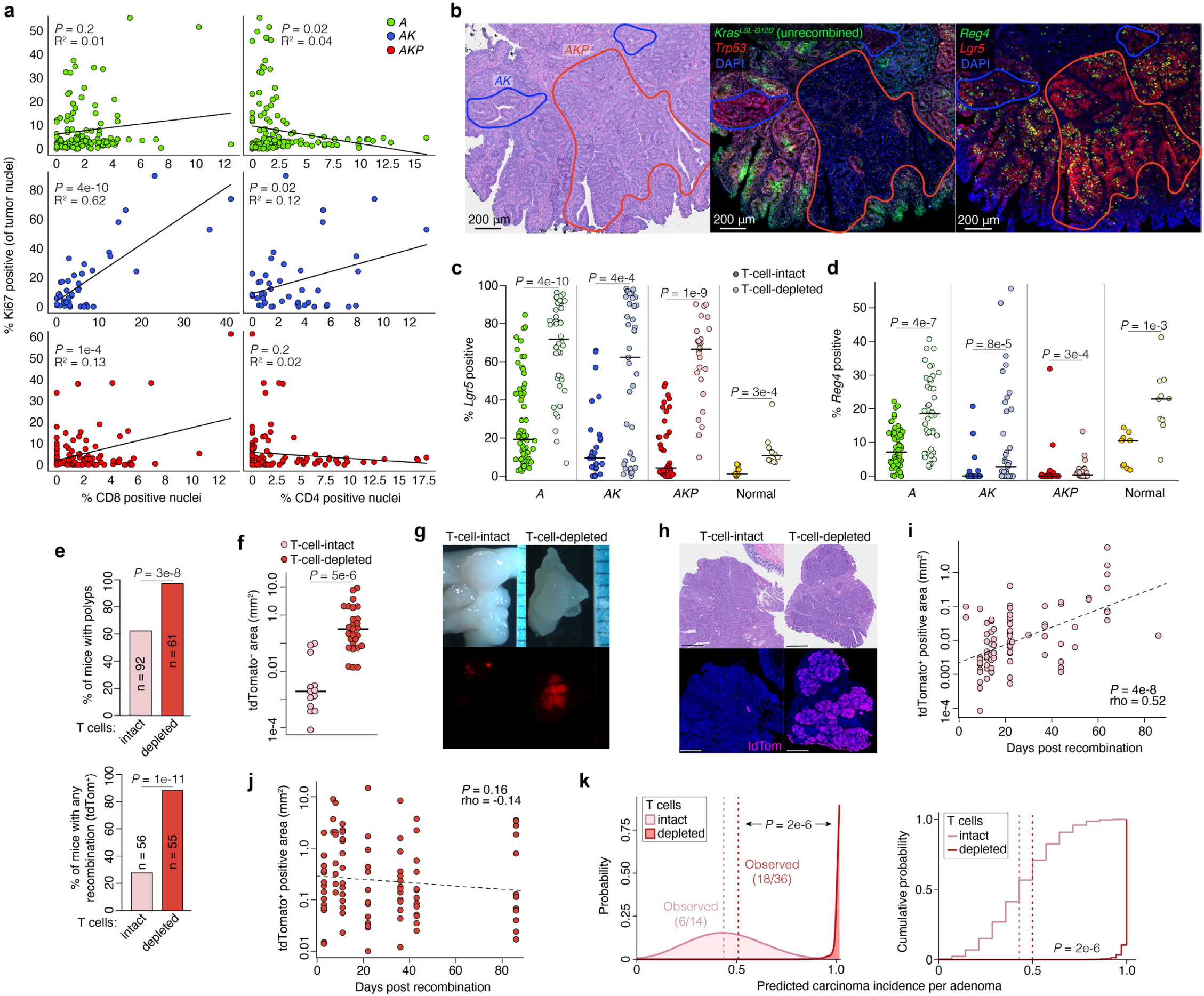
T cells support malignant precursor fitness and progression. **a**, Correlation of tumor proliferation (percent Ki67^+^) with CD4^+^ or CD8^+^ T-cell density across A (*n* = 142), AK (*n* = 43) and AKP (*n* = 111) regions from 5 AtoKP polyps. **b**, Representative AtoKP polyp with AK (blue outline) and AKP (red outline) regions, showing H&E and RNA ISH for *Kras^LSL-G12D^* and *Trp53^flox^* recombination, *Lgr5* and *Reg4*. **c-d**, Percentage of *Lgr5^+^* **(c)** and *Reg4^+^* **(d)** cells in A, AK and AKP tumor and normal colon regions of T-cell-intact (*n* = 10) and T-cell-depleted (*n* = 6) AtoKP polyps at 9-12 weeks post-recombination (T-cell-intact regions: 62 A, 27 AK, 39 AKP, 9 normal; T-cell-depleted regions: 42 A, 39 AK, 26 AKP, 10 normal). **e**, Percentage of T-cell-intact and T-cell-depleted AtoKP mice with polyps (top) and polyps with detectable tdTomato^+^ recombination (bottom). **f-h**, tdTomato^+^ area in T-cell-intact (*n* = 13) and T-cell-depleted (*n* = 27) AtoKP polyps **(f)**, with representative stereoscope **(g)** and H&E and tdTomato IF **(h)** images. Ruler in mm. **i-j**, tdTomato^+^ region size across post-recombination time points in T-cell-intact **(i)** and T-cell-depleted **(j)** AtoKP polyps. **k**, Bayesian modeling of carcinoma incidence relative to initial tdTomato^+^ recombination area, showing posterior predictive probability distributions (left; interpolated for visualization) and cumulative distributions (right) of the fraction of AtoKP polyps with carcinoma in T-cell-intact and T-cell-depleted mice. Dashed lines indicate observed carcinoma incidences. *P* values: Pearson’s correlation (a); Wilcoxon rank-sum test (c,d,f); Fisher’s exact test (e); Spearman’s correlation (i,j); One-sided posterior predictive test (k).

**Figure 5.**
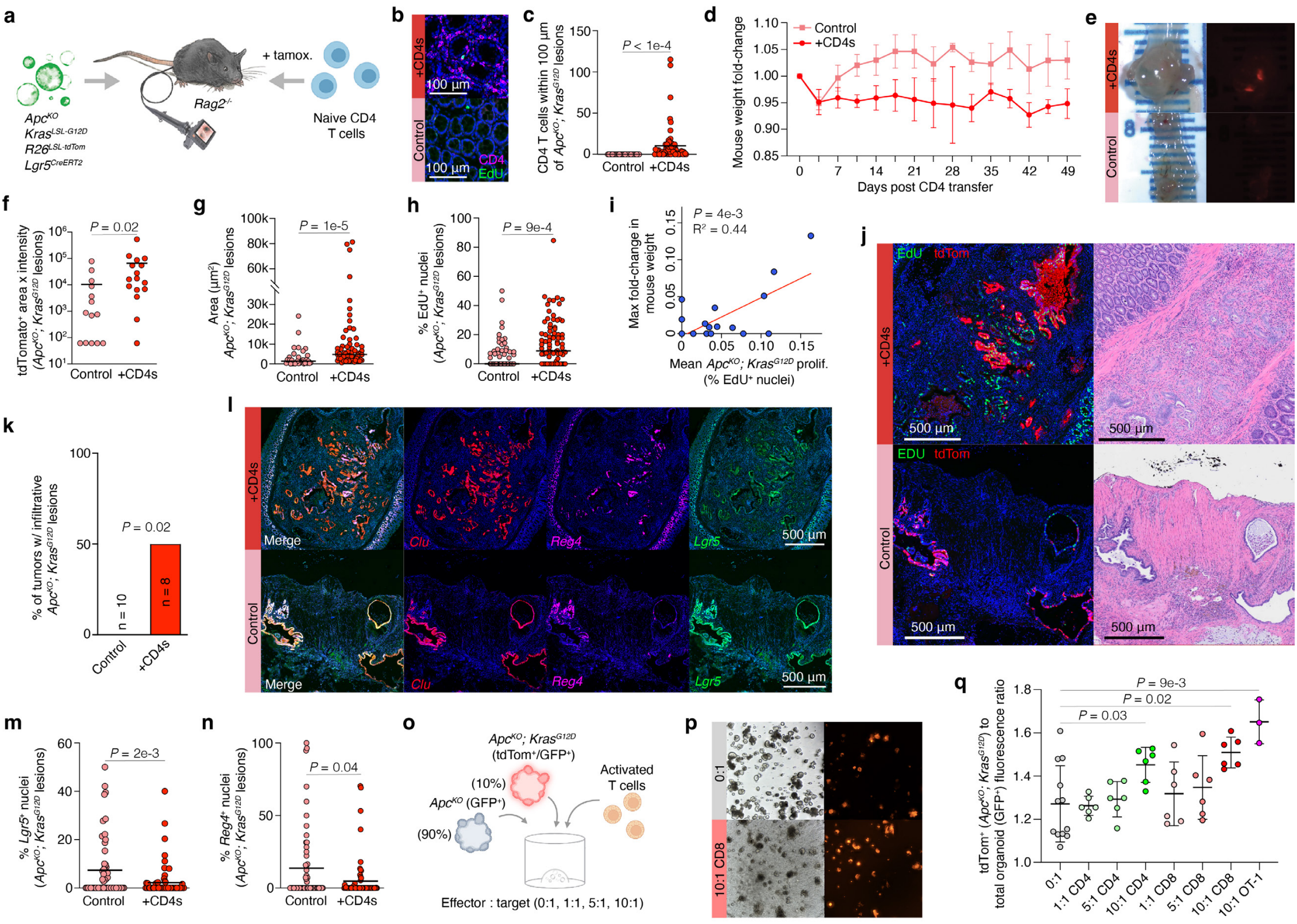
T-cell inflammation cooperates with oncogenic KRAS to drive malignant progression. **a,** Schematic of the AtoK CD4 T-cell-mediated colitis model. AtoK organoids were transplanted into the distal colon of *Rag2*^−/−^ mice, followed by tamoxifen-induced recombination and transfer of naïve CD4 T cells. **b-c**, Representative CD4 IF of normal colons from *Rag2*^−/−^ mice with or without CD4 T-cell transfer **(b)**, and quantification of CD4 T cells within and adjacent to AK (tdTomato^+^) lesions **(c)**. **d**, Body weight of AtoK tumor-bearing mice with (*n* = 6) or without (*n* = 5) CD4 T-cell transfer over time. **e-h**, Representative stereoscope brightfield and tdTomato fluorescence images of AtoK colon tumors with or without CD4 T-cell transfer **(e)**, quantification of tdTomato^+^ lesion area weighted by mean fluorescence intensity from stereoscope images (control: 8 tumors, 14 regions; CD4 T-cell transfer: 11 tumors, 16 regions) **(f)**, tdTomato^+^ lesion size by IF (control: 4 tumors, 33 regions; CD4 T-cell transfer: 6 tumors, 67 regions) **(g)**, and percentage of EdU^+^ nuclei within AK lesions (control: 4 tumors, 58 regions; CD4 T-cell transfer: 6 tumors, 86 regions) **(h)**. **i**, Correlation between maximum foldchange in mouse weight and proliferation of the AK tumor fraction. **j-k**, Representative tdTomato and EdU IF and H&E of AtoK tumors with or without CD4 T-cell transfer **(j)**, and fraction of tumors showing histologic malignancy **(k)**. **l-n**, RNA ISH for *Lgr5*, *Reg4*, and *Clu* in representative AtoK tumors with or without CD4 T-cell transfer **(l)**, and quantification of percent *Lgr5^+^* **(m)** and *Reg4^+^* **(n)** nuclei in individual AK regions from 4 control (*n* = 68) and 6 CD4 T-cell transfer (*n* = 57) tumors. **o**, Schematic of the in vitro A and AK organoid competition assay with activated T-cell co-culture. **p-q**, Representative brightfield and tdTomato fluorescence of organoids co-cultured with activated CD8 T cells at the indicated effector-to-target (E:T) ratios **(p)**, and relative AK organoid abundance, measured by the tdTomato:GFP fluorescence ratio, following co-culture with activated CD4, CD8 or OT-1 T cells at the indicated E:T ratios **(q)**. *P* values: Wilcoxon rank-sum test (c,f-h,m-n), Spearman correlation (i), Fisher’s exact test (k), and Wilcoxon rank-sum test with Holm correction for multiple comparisons (q).

Although AKP regions showed less enrichment of the regenerative program compared to AK regions **(Fig. 3a, Supp. Fig. 4)**, infiltrative AKP regions were strongly enriched for regenerative genes, consistent with the association of this program with early invasion^19^ **(Fig. 3g-h)**. Mesenchymal-like AKP regions were instead most strongly enriched for genes associated with epithelial-to-mesenchymal transition (EMT), while retaining regenerative gene expression **(Fig. 3h, Supp. Fig. 5d)**. While regenerative and EMT programs were correlated across Visium HD spots, AKP regions contained the most highly EMT-enriched spots, which were distinct from AKP spots with highest regenerative program enrichment **(Fig. 3i)**. Thus, *Trp53* loss was associated with diversification into heterogeneous malignant epithelial states, consistent with our histologic observations **(Fig. 2j)** and the established role of *Trp53* in constraining epithelial plasticity^33–35^. Indeed, across all samples, only AKP regions acquired infiltrative or mesenchymal-like histology **(Fig. 3j)**, whereas AK regions remained uniformly glandular and low-grade **(Fig. 3j-k)**.

Despite regenerative reprogramming, AK lesions were less proliferative than A lesions **(Fig. 3l-m, Supp. Fig. 5e)**, potentially reflecting the slower cycling nature of some regenerative stem cell states^36–38^. This was unlikely due to widespread oncogene-induced senescence^39,40^, as AK lesions were not significantly enriched for transcriptional signatures of senescence **(Supp. Fig. 5e)**. Reduced proliferation following stepwise *Kras^G12D^* acquisition was independently reproduced in two additional models of stepwise progression—orthotopically transplanted *Kras^LSL-G12D^; R26^LSL-tdTomato^; Lgr5^CreERT^*^2^ organoids^27^ and focal *Apc*-mutant colon adenomas generated in *Kras^LSL-G12D^; R26^Cas^*^9^*^/LSL-tdTomato^; Lgr5^CreERT^*^2^ mice **(Supp. Fig. 5g-h)**. Both proliferation and size were also significantly reduced in AK regions relative to tdTomato^+^ A regions of adenomas generated in littermates lacking the *Kras^LSL-G12D^* allele **(Supp. Fig. 5i-k)**, demonstrating that these effects were specific to oncogenic activation of *Kras*.

The reduced proliferation, size, and relative paucity of AK compared with AKP regions at late timepoints **(Fig. 2d, Supp. Fig. 3, Supp. Fig. 5g-k)**, despite the greater recombination efficiency of *Kras^LSL-G12D^* relative to *Trp53^flox^* alleles^31^, raised the possibility that the increased T-cell infiltration of AK lesions **(Fig. 2i-j)** reflected immune surveillance. To test this possibility, we induced stepwise progression in the AtoKP model **(Fig. 2a-b)** while continuously depleting CD4 and CD8 T cells. Rather than rescuing AK fitness, T-cell depletion was accompanied by a progressive reduction in AK proliferation and lesion size over time **(Fig. 3n-o)**. Thus, the fitness deficit associated with *Kras^G12D^* acquisition cannot be explained by T-cell-mediated immune surveillance. Instead, acquisition of oncogenic *Kras* within established *Apc*-mutant adenomas induced regenerative reprogramming while paradoxically reducing proliferative and clonal fitness across multiple models, demonstrating that stepwise activation of *Kras^G12D^* in established polyps is insufficient to drive malignant progression.

### T cells support malignant precursor fitness

To determine how local T-cell infiltration relates to the fitness of malignant precursors, we examined associations between T-cell density, tumor cell proliferation and epithelial cell state. In T-cell-intact AtoKP tumors, CD8 T-cell density was unrelated to proliferation of A regions, whereas CD4 T-cell density was negatively correlated with proliferation of A regions **(Fig. 4a)**. Strikingly, both CD4 and CD8 T-cell density positively correlated with proliferation of AK regions, while CD8 T-cell density was also positively correlated with proliferation of AKP regions **(Fig. 4a)**. T-cell depletion also profoundly altered epithelial cell state. A, AK, and AKP regions, as well as surrounding normal epithelium, showed significantly increased expression of the homeostatic stem cell niche markers *Lgr5* and *Reg4* compared with their T-cell-intact counterparts **(Fig. 4b-c)**. This retention of homeostatic identity contrasted with the pronounced loss of homeostatic programs observed in AK and AKP regions of T-cell-intact tumors **(Fig. 3a-d, Supp. Fig. 5a-b)**, despite concomitant induction of regenerative genes in T-cell-depleted tumors **(Supp. Fig. 5l)**. Together, these findings establish that local T-cell infiltration drives loss of homeostatic epithelial identity and is associated with increased proliferative fitness of malignant precursors.

The effects of T cells were highly stage dependent. At tumor initiation, T-cell depletion significantly increased both adenoma formation and subsequent recombination within established polyps **(Fig. 4e-h)**. The latter effect likely reflects immune editing against the lentivirally encoded intein-CreC, a foreign antigen, analogous to immune editing we previously observed in autochthonous colon tumors expressing a model T-cell neoantigen^41^. After recombination, however, this relationship reversed, with recombined regions expanding over time in T-cell-intact, but not T-cell-depleted, tumors **(Fig. 4i-j)**, further supporting a role for T cells in promoting the fitness of malignant precursor populations.

This stage dependence was also evident in progression to histologic malignancy. Despite an approximately 100-fold increase in initial recombination efficiency in T-cell-depleted tumors **(Fig. 4f-h)**, progression to carcinoma at 9-12 weeks post-induction (18 of 36 polyps) was not significantly increased compared to T-cell-intact tumors (6 of 14 polyps). Thus, the much higher number of initially recombined cells at risk for progression did not translate into a corresponding increase in carcinoma incidence. Modeling carcinoma incidence relative to the initial opportunity for progression, estimated from early recombined tumor area, revealed a highly significant reduction in the number of T-cell-depleted tumors with carcinoma compared to model predictions (see Methods) **(Fig. 4k)**.

T-cell depletion was nevertheless incomplete. Although CD8 T cells were nearly completely eliminated in blood and tumors, residual CD4 and double-negative (CD3^+^CD4^−^CD8^−^) T cells persisted in tumors **(Supp. Fig. 5m-o)**. Notably, AK regions in T-cell-depleted tumors were preferentially localized to luminal tumor borders, where residual T-cell infiltration and proinflammatory transcriptional programs were greatest **(Supp. Fig. 5o-q)**. Thus, residual proinflammatory niches may support malignant precursors despite systemic T-cell depletion, potentially contributing to continued malignant progression in these tumors.

### T cells license KRAS oncogenicity

To directly test the role of T-cell inflammation in promoting the fitness and progression of newly arising *Kras*-mutant cells, we used an orthogonal model of stepwise progression in which *Kras^G12D^* is induced within established *Apc^KO^* colon adenomas in *Rag2*^−/−^ mice, which lack mature B and T cells **(Fig. 5a)**. In immunodeficient mice, transfer of naïve CD4 T cells induces colitis^42,43^. We therefore transferred naïve CD4 T cells 3 days after tamoxifen-induced recombination of *Kras^LSL-G12D^* and *R26^LSL-tdTomato^*. CD4 T cells were absent from control mice, as expected, whereas T-cell-transferred mice showed substantial infiltration within the normal colon and in proximity to AK lesions **(Fig. 5b-c)**. T-cell-transferred mice also showed reduced body weight **(Fig. 5d)** and increased colonic epithelial γ-H2AX staining **(Supp. Fig. 6a)**, a marker of DNA damage elevated in ulcerative colitis^44^. Together, these phenotypes confirm induction of CD4 T-cell-mediated colitis.

**Figure 6.**
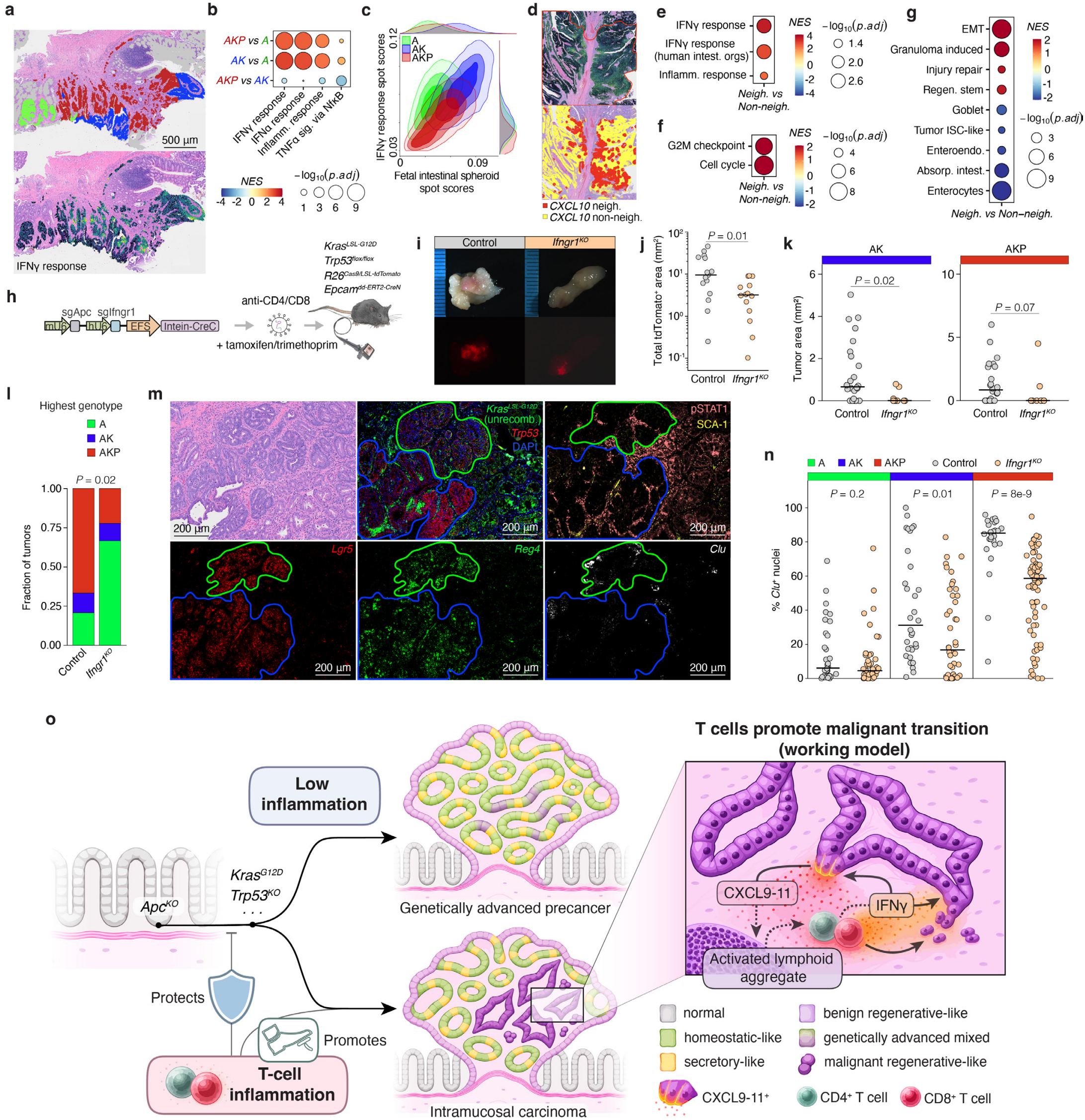
IFNγ reinforces regenerative stem cell reprogramming and promotes malignant progression. **a-b**, Visium HD spatial analysis of a representative immune competent AtoKP adenoma with carcinoma, showing A, AK and AKP genotype annotations and IFNγ Response gene set expression **(a)**, and GSEA for the indicated gene sets and pairwise genotype comparisons **(b)**. **c**, Density distributions of Fetal Intestinal Spheroid versus IFNγ Response gene set UCell scores across epithelial Visium HD spots from A, AK and AKP regions of all immune competent AtoKP tumors (*n* = 5). **d**, IFNγ Response gene set expression and spatial distribution of *CXCL10*-expressing hotspots in human IMC specimen NH2847. **e-g**, GSEA of differentially expressed genes between IMC epithelial spots neighboring versus non-neighboring *CXCL10*-expressing hotspots for inflammatory **(e)**, proliferative **(f)**, and epithelial differentiation **(g)** gene sets in NH2847. **h**, Schematic of the autochthonous AtoKP model incorporating a second sgRNA targeting *Ifngr1* in the initiating lentivirus. **i-j**, Representative stereoscope brightfield and fluorescence images of colon tumors from control (*Olfr102*-targeted) and *Ifngr1*-targeted AtoKP mice **(i)** with associated quantification of total recombination (tdTomato^+^) area **(j) (**n = 15 control, 14 *Ifngr1*-targeted tumors). **k**, Total AK and AKP tumor area (n = 24 control, 9 *Ifngr1*-targeted tumors). **l**, Fraction of tumors in (k) classified as containing any area of highest genotype, with AKP > AK > A. **m**, Representative *Ifngr1*-targeted tumor containing A (green outline) and AK (blue outline) regions, with H&E (top left), *Kras^LSL-G12D^* and *Trp53* RNA ISH (top middle), pSTAT1 and SCA-1 IF (top right), and *Lgr5* (bottom left), *Reg4* (bottom middle), and *Clu* (bottom right) RNA ISH. **n**, Quantification of percent *Clu*^+^ nuclei (RNA ISH) in individual regions of the indicated genotypes from 5 control and 7 *Ifngr1*-targeted tumors in (k) (control: 33 A, 32 AK, 26 AKP regions; *Ifngr1*-targeted: 49 A, 44 AK, 71 AKP regions). *P* values: Wilcoxon rank-sum test (j-k,n), Fisher’s exact test (l). **o,** Mechanistic summary illustrating the stage-dependent effects of T-cell immunity, from protective immunosurveillance during colon tumor initiation to inflammatory promotion of malignant progression. The inset depicts a working model in which epithelial production of IFNγ-inducible chemokines and local T-cell activation may establish a self-reinforcing inflammatory niche. Tumor-intrinsic IFNγ signaling reinforces regenerative epithelial features and promotes clonal expansion, while T-cell inflammation more broadly promotes the acquisition of invasive histological features, including tumor budding. Solid arrows denote experimentally supported or established biological relationships, whereas dashed arrows denote inferred relationships.

In this inflammatory setting, the fate of newly arising *Kras*-mutant cells was markedly altered. Stereoscopic fluorescence imaging of whole tumors revealed an ∼7-fold increase in tdTomato signal in T-cell-transferred mice compared to controls **(Fig. 5e-f)**. Consistent with this increase, quantification by IF showed that AK lesions were significantly larger and more proliferative in the context of T-cell transfer **(Fig. 5g-h)**. AK proliferation also correlated positively with colitis severity, as measured by weight loss **(Fig. 5i)**. Strikingly, whereas AK lesions in control mice remained uniformly well-differentiated and glandular, some AK lesions in T-cell-transferred mice acquired marked tumor infiltrative histology, with irregular epithelial projections and buds **(Fig. 5j)**. This histologic malignancy was observed in 4 of 8 mice following T-cell transfer compared with 0 of 10 controls **(Fig. 5k)**, with AK lesions of T-cell-transferred mice showing significantly decreased expression of the homeostatic niche markers *Lgr5* and *Reg4* and robust expression of the regenerative marker *Clu* **(Fig. 5l-n, Supp. Fig. 6b)**, reminiscent of malignant progression in the AtoKP autochthonous model **(Fig. 3, Supp. Fig. 5)**. Thus, CD4 T-cell-mediated inflammation reverses the fitness deficit imposed by stepwise acquisition of oncogenic *Kras*, licensing its ability to drive malignant progression.

To distinguish direct effects of T cells on tumor epithelium from indirect remodeling of the tumor microenvironment, we established an in vitro competition assay in which mixed A and AK organoids were co-cultured with activated T cells **(Fig. 5o)**. Both CD4 and CD8 T cells dose-dependently increased the relative abundance of AK organoids, demonstrating preferential support of *Kras*-mutant cells in the absence of other immune and stromal populations and suggesting that this effect is not restricted to a specific T-cell subset **(Fig. 5p-q, Supp. Fig. 6c-d)**. Moreover, activated T-cell receptor (TCR)-transgenic OT-1 T cells^45^ increased AK fitness despite the absence of their cognate MHC-I epitope SIINFEKL in the organoids **(Fig. 5q)**, indicating that cognate TCR:MHC-I recognition of tumor cells is dispensable. Together, these findings support a direct effect of activated T cells on the relative fitness of *Kras*-mutant precancerous cells that does not require antigen recognition, implicating T-cell-derived soluble factors as mediators of this interaction.

### IFNγ signaling promotes malignant progression

Given that IFNγ is a canonical effector cytokine secreted by activated CD4 and CD8 T cells, among other T cell populations, and that IFNγ-inducible chemokines are enriched in IMC **(Fig. 1k-l, Supp. Fig. 2b-c)**, we investigated the spatial distribution and associations of the IFNγ transcriptional response program during malignant progression. In the autochthonous AtoKP model, AK and AKP epithelial regions were significantly enriched for IFNγ- and other inflammatory-response programs **(Fig. 6a-b)** and expressed elevated levels of IFNγ-inducible chemokines **(Supp. Fig. 7a)**. Across individual tumor epithelial Visium HD spots, the IFNγ-response program also strongly correlated with regenerative stem cell programs **(Fig. 6c, Supp. Fig. 7b)**, particularly within AK spots, which showed the greatest enrichment for both programs. This is consistent with the reported role of IFNγ in inducing a fetal-like regenerative epithelial state during intestinal infection and repair^46^. Transcriptionally similar regenerative programs are co-opted in CRC and have been implicated in invasion and metastasis^16,19,20^. While oncogenic *Kras* itself can promote regenerative reprogramming in colon tumors^17,32^ **(Fig. 3a-d)**, our results suggest that IFNγ signaling may further reinforce this program.

The spatial association between IFNγ-response and regenerative programs was also evident during early malignant progression in human colon polyps. Epithelial IMC regions were increased for the IFNγ-response program compared with LGD, particularly around IFNγ-inducible chemokine hotspots **(Fig. 6d-e, Supp. Fig. 7c)** associated with T-cell infiltration **(Fig. 1l-n, Supp. Fig. 2c-d)**. Within IMC, tumor epithelial regions neighboring these hotspots were enriched for proliferative, regenerative, injury-repair, and EMT programs relative to non-neighboring IMC epithelial regions, with reciprocal depletion of homeostatic intestinal programs **(Fig. 6f-g)**. Thus, across mouse and human, the epithelial IFNγ-response program spatially coincides with regenerative epithelial features during colorectal malignant evolution.

To test the functional contribution of tumor-intrinsic IFNγ signaling to malignant progression in vivo, we replaced the control sgRNA targeting the neutral locus *Olfr102* in the AtoKP lentiviral vector **(Fig. 2a)** with an sgRNA targeting the IFNγ receptor (*Ifngr1*). Because IFNγ-responsive epithelial niches persisted following systemic T-cell depletion **(Supp. Fig. 5q)** and half of tumors still progressed to carcinoma, we induced adenomas and progression-associated mutations under continuous T-cell depletion **(Fig. 6h)**, which markedly increases both adenoma formation and recombination efficiency **(Fig. 4e-f)**. Despite comparable adenoma formation and initial recombination efficiency **(Supp. Fig. 7d-f)**, *Ifngr1*-targeted tumors exhibited a significant reduction in recombined (tdTomato^+^) tumor area at endpoint **(Fig. 6i-j, Supp. Fig. 7g)**, including significantly smaller AK regions that comprised a reduced fraction of total tumor area, with a similar trend observed for AKP regions **(Fig. 6k, Supp. Fig. 7h)**. Moreover, *Ifngr1*-targeting significantly increased the proportion of benign tumors lacking detectable AKP regions **(Fig. 6l, Supp. Fig. 7i)**, despite robust initial recombination being confirmed by fluorescent colonoscopy imaging in all tumors **(Supp. Fig. 7f)**. Histological examination revealed carcinoma in 22% (2/9) of *Ifngr1*-targeted tumors compared to 50% (18/36) of controls, although this difference did not reach statistical significance.

To validate tumor-restricted disruption of IFNγ signaling and investigate its effects on markers of the regenerative epithelial state, we performed IF and RNA ISH on serial tumor sections. Consistent with *Ifngr1* knockout, epithelial STAT1 phosphorylation was markedly diminished in all targeted tumors including A, AK, and AKP regions, despite preserved nuclear staining in adjacent normal epithelium and stroma **(Fig. 6m, Supp. Fig. 7j)**. Critically, *Ifngr1* targeting reduced expression of the regenerative epithelial markers *Clu* (RNA ISH) and SCA-1 (IF) specifically within AK and AKP, but not A, regions **(Fig. 6m-n, Supp. Fig. 7j-k)**. Interestingly, *Lgr5* and *Reg4* expression were significantly reduced in A, but unchanged in AK and AKP, regions **(Supp. Fig. 7j-l)**, suggesting genotype-dependent effects of IFNγ signaling on epithelial cell-state programs. Together, these in vivo studies establish tumor-intrinsic IFNγ signaling as a promoter of progression-associated clonal expansion that reinforces regenerative epithelial features and facilitates, but is not strictly required for, malignant transition.

## DISCUSSION

Although the genetic events underlying CRC progression are well defined^1,22,23^, the cellular and microenvironmental mechanisms governing the transition from benign polyp to incipient carcinoma remain poorly understood. Here, we deeply profiled human intramucosal carcinoma, the earliest histological stage of malignancy in the adenoma-to-carcinoma sequence. We also developed new mouse models that enable functional deconstruction of malignant progression as driver mutations are sequentially acquired, a defining feature of human CRC evolution^1–3^ that most models do not capture. Using these models, we performed the first direct investigation of the consequences of stepwise acquisition of oncogenic *Kras* during benign-to-malignant transition in the colon. Together, these complementary approaches interrogate malignant transition before submucosal invasion and the extensive stromal remodeling associated with invasive CRC^19^. Across both species, this transition was associated with localized adaptive immune activation, IFNγ-responsive epithelial programs, and regenerative reprogramming. Similar adaptive immune remodeling occurs in preinvasive carcinomas of the breast^47^, pancreas^48^, lung^49^, and skin^50^, suggesting that it may be a general feature of early malignant evolution across epithelial tissues.

It is well-established that adaptive immunity can constrain cancer development, with progressive T-cell dysfunction and immunosuppression characterizing advanced disease. However, models in which oncogenic alterations preexist or are induced simultaneously can obscure tumor stage-specific effects of adaptive immunity. Our stepwise progression models revealed a striking stage-specific reversal in T-cell effects, from limiting adenoma initiation to supporting malignant transition. T-cell infiltration positively correlated with proliferation of AK and AKP lesions but not surrounding A regions, while T-cell depletion increased adenoma formation but impaired subsequent expansion of AK and AKP lesions and reduced progression to carcinoma relative to the number of mutant cells at risk.

Surprisingly, stepwise acquisition of *Kras^G12D^* decreased proliferation across three independent in vivo models, with AK lesions contracting over time and remaining histologically benign even in T-cell-depleted mice. In contrast, CD4 T-cell-mediated colitis rescued this fitness deficit, increasing proliferation, clonal expansion, and progression to histological malignancy. T-cell context also shaped regenerative stem cell identity, a state induced by oncogenic *Kras*^17,32^ and associated with malignant progression and metastasis in CRC^16–21^. Although *Kras^G12D^* enriched regenerative and depleted homeostatic stem cell programs, this transition was incomplete in the context of T-cell depletion, with marked retention of homeostatic stem cell niche markers.

These findings challenge the prevailing view that acquisition of oncogenic *KRAS* intrinsically drives colorectal tumor progression. Instead, when acquired stepwise within an established adenoma, oncogenic *Kras* imposed a fitness cost, producing a regeneration-primed but competitively disadvantaged state whose fate depended on inflammatory context. This contrasts with the increased fitness of *Kras*-mutant cells in the normal intestinal epithelium^51^ and enhanced tumorigenesis when *Apc*/*Kras* are mutated simultaneously^52^ or *Kras* mutation precedes *Apc* loss^53^. These settings differ fundamentally from stepwise acquisition of *Kras^G12D^* in established polyps, where neighboring *Apc*-mutant cells may impose growth constraints through clonal competition and secreted antagonists^54^. Moreover, widespread intestinal recombination in prior models with simultaneous *Apc/Kras* mutation limited analyses to short-term effects^52^, whereas the fitness deficit in our models only emerged at 6-10 weeks. Thus, the fitness consequences of oncogenic mutations likely depend on their order of acquisition, tissue context, and the timescale over which selection occurs.

Activated T cells directly increased the relative fitness of AK cells in competition assays independent of cognate antigen recognition, implicating soluble T-cell-derived signals. Consistent with a functional role for IFNγ signaling in inflammatory clonal selection during malignant progression, tumor-intrinsic disruption of the IFNγ receptor impaired the expansion of progression-associated mutant clones in vivo. Notably, this effect was observed despite near complete depletion of CD8 T cells within the tumors, implicating a tumor-promoting function of IFNγ signaling beyond conventional mechanisms of adaptive immune evasion like PD-L1-dependent suppression of cytotoxic T cells. Furthermore, the spatial association between IFNγ-response and regenerative epithelial transcriptional programs in mouse and human tumors, together with reduced expression of the regenerative markers *Clu* and SCA-1 following *Ifngr1* disruption, suggests that IFNγ signaling further reinforces features of the regenerative epithelial state primed by oncogenic *Kras*. These findings complement recent evidence that trophocyte-like cancer-associated fibroblasts induce oncofetal reprogramming at the invasive front of early human CRC^19^, implicating inflammatory regulation of related regenerative features at an earlier stage of malignancy, before tumor cells breach the mucosa and establish an extensive fibrotic niche.

The extent to which malignant progression depends on inflammation is also likely shaped by mutational context. Whereas AK lesions remained histologically benign in our autochthonous model, CD4 T-cell-mediated colitis enabled their malignant progression in the organoid transplantation model. In contrast, malignant progression of AKP lesions was reduced, but not eliminated, by T-cell depletion and disruption of tumor-intrinsic IFNγ signaling. Given the role of *Trp53* in constraining epithelial plasticity and terminating injury-induced regenerative states^33–35^, sustained inflammation may overcome a *Trp53*-dependent barrier to malignant progression by reinforcing regenerative identity and licensing the plasticity of *Kras*-mutant cells. Loss of *Trp53* may, in turn, lessen the dependence of these cells on extrinsic inflammatory signals to engage regenerative and invasive epithelial programs.

Altogether, our findings support a model of inflammatory clonal selection in which T-cell inflammation shapes the evolutionary consequences of oncogenic mutations **(Fig. 6o)**. Rather than simply accelerating growth, inflammation alters the epithelial fitness landscape to favor positive selection of regeneration-primed *Kras*-mutant populations and their transition to malignancy. This behavior parallels physiological wound repair, in which regenerative epithelial cells migrate and expand in close coordination with local inflammation. This framework provides one explanation for why genetically advanced precancers can remain indolent and why conditions that disrupt tissue homeostasis, including inflammatory bowel disease, increase CRC risk^10–14^. Our findings also raise questions regarding the subsets, differentiation states, and antigen specificity of T cells that promote malignant progression, including whether this activity reflects tumor-directed immunity or collateral responses against non-tumor antigens. Beyond IFNγ, other T-cell-derived signals may cooperate to endow regenerative epithelial states with invasive potential, either directly or through interactions with other components of the premalignant niche. A particularly important challenge will be to identify factors that disrupt tissue homeostasis to initiate or amplify tumor-promoting inflammation. Future investigation of how dietary, microbial, and other environmental factors reshape epithelial-immune crosstalk during stepwise cancer progression may reveal opportunities to intercept precancer before invasion.

---

**Supplementary Figure 1.**
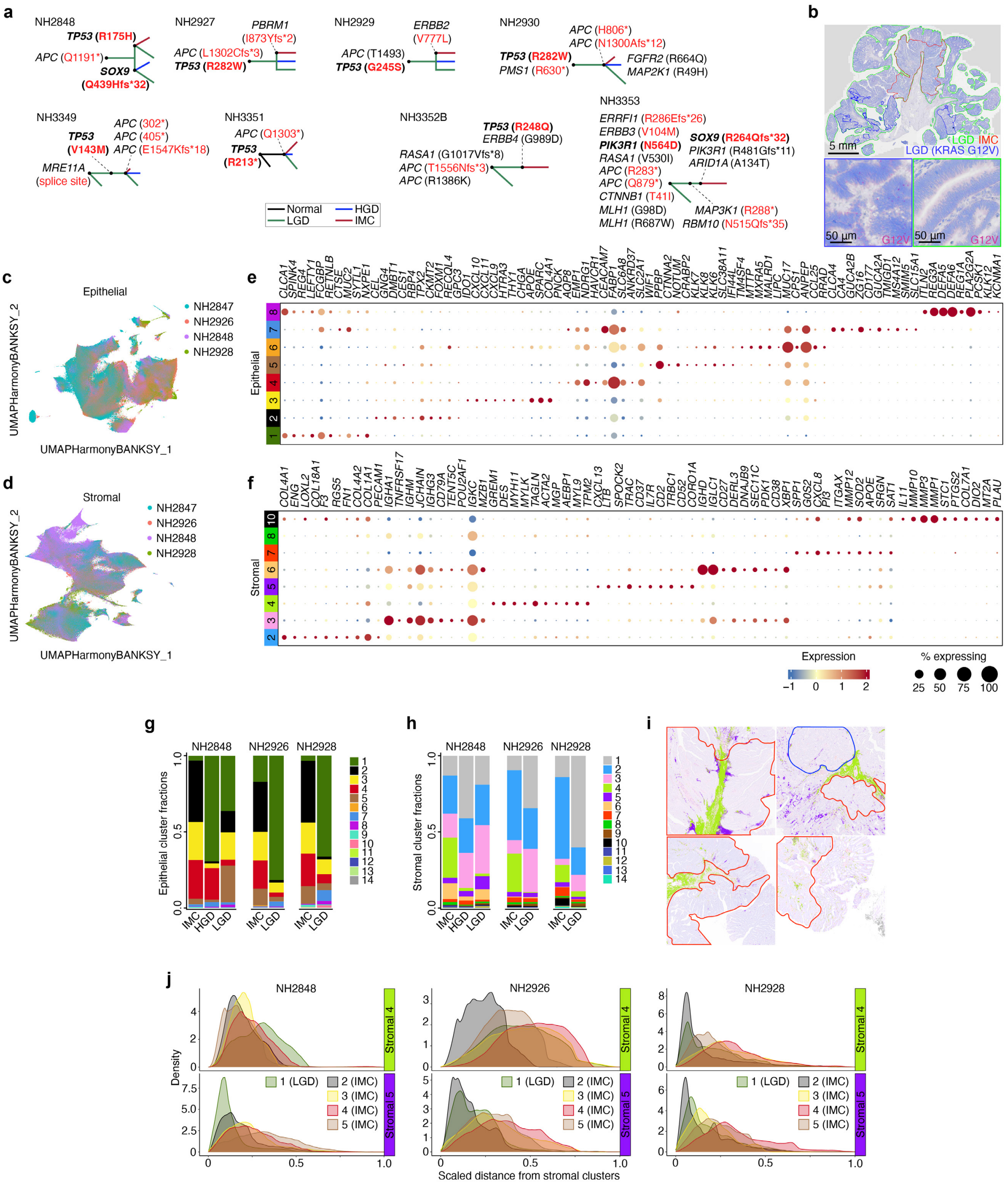
Human intramucosal carcinoma exhibits epithelial and stromal remodeling. **a**, Predicted clonal relationships between driver mutations based on MSK-IMPACT and region-specific Sanger sequencing of four human IMC specimens. **b**, *KRAS^G12V^*-specific RNA ISH (BaseScope) of human IMC specimen NH2847. Red outline = IMC, green outline = LGD, blue outline = *KRAS^G12V^* LGD. **c-d**, Harmonized UMAPs of epithelial **(c)** and stromal **(d)** Visium HD spots across human specimens. **e-f**, Top differentially expressed genes across harmonized epithelial **(e)** and stromal **(f)** BANKSY clusters. **g-h**, Proportions of epithelial **(g)** and stromal **(h)** clusters within (and immediately proximal to, for stromal) IMC, HGD, and LGD across indicated specimens. **i**, Spatial distributions of stromal clusters 4 and 5 across all specimens. Red outline = IMC, blue outline = HGD. **j**, Density distributions of scaled distances from indicated stromal cluster spots to nearest epithelial cluster spots in the indicated specimens.

**Supplementary Figure 2.**
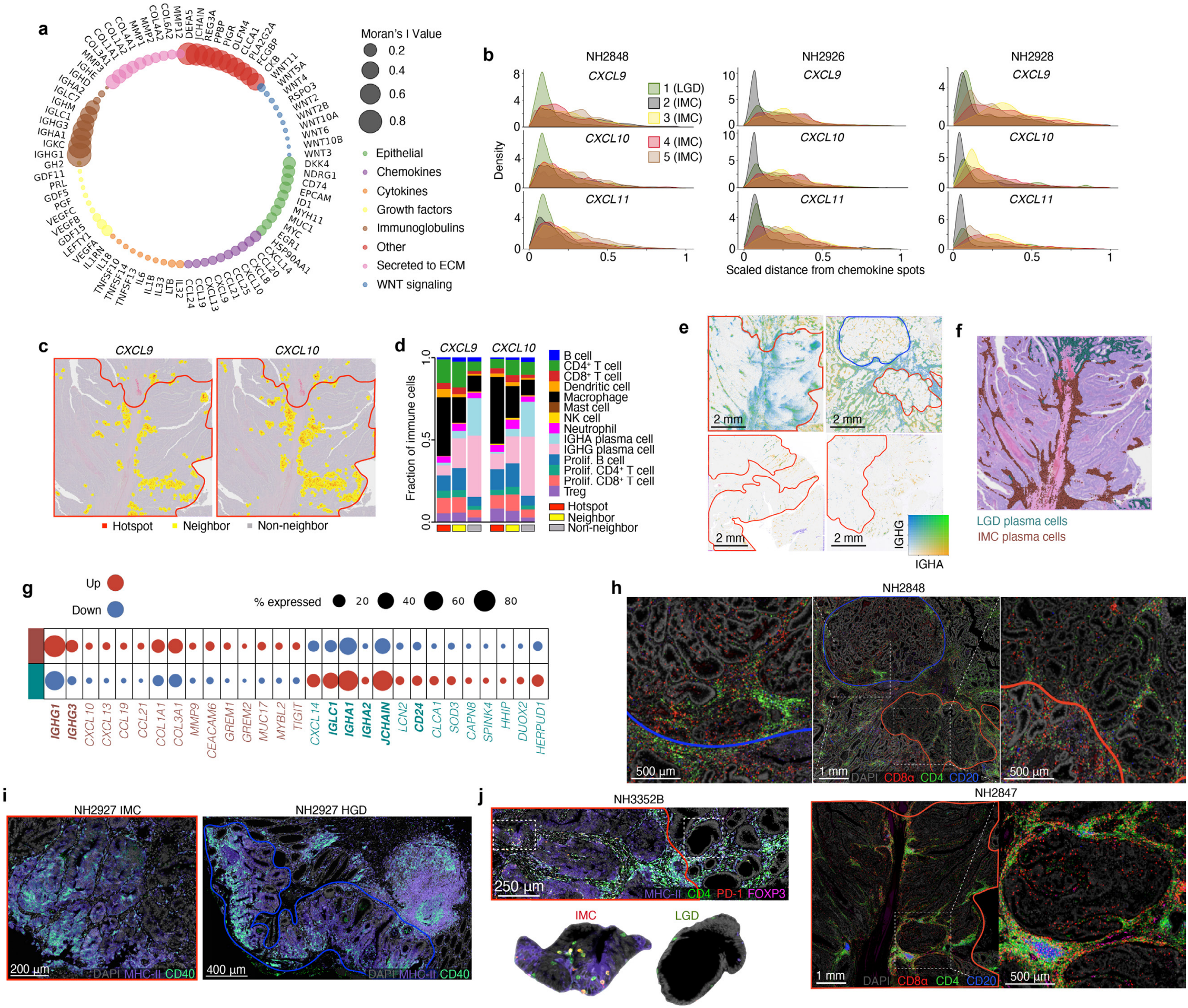
Spatial features of adaptive immune activation in early human malignancy. **a**, Top spatially variable secreted factors and other genes in human Visium HD data. **b**, Density distributions of scaled distances from indicated chemokine-expressing spots to nearest epithelial cluster spots in the indicated specimens. **c-d**, Spatial distribution of *CXCL9-* and *CXCL10*-expressing hotspots **(c)** and proportions of immune cells within these hotspots, neighboring regions, and non-neighboring regions **(d)** in specimen NH2847. **e**, Spatial distribution of *IGHA* and *IGHG* across all specimens. **f-g,** Spatial distribution of plasma cells classified as LGD- and IMC-associated based on location within or proximal to pathologist annotations **(f)**, and top differentially expressed genes between LGD- and IMC-associated plasma cells **(g)** in NH2847. **h**, Representative IF of T- and B-cell markers in specimens NH2848 and NH2847. **i-j**, Representative IF highlighting tumor-specific expression of antigen presentation markers (MHC-II, CD40) in HGD and IMC regions of specimens NH2927 **(i)** and NH3352B **(j)**, with PD-1^+^/FOXP3^−^ CD4 T cells (orange) and individual IMC and LGD glands shown in (j). In (h-j), red outline = IMC, blue outline = HGD.

**Supplementary Figure 3.**
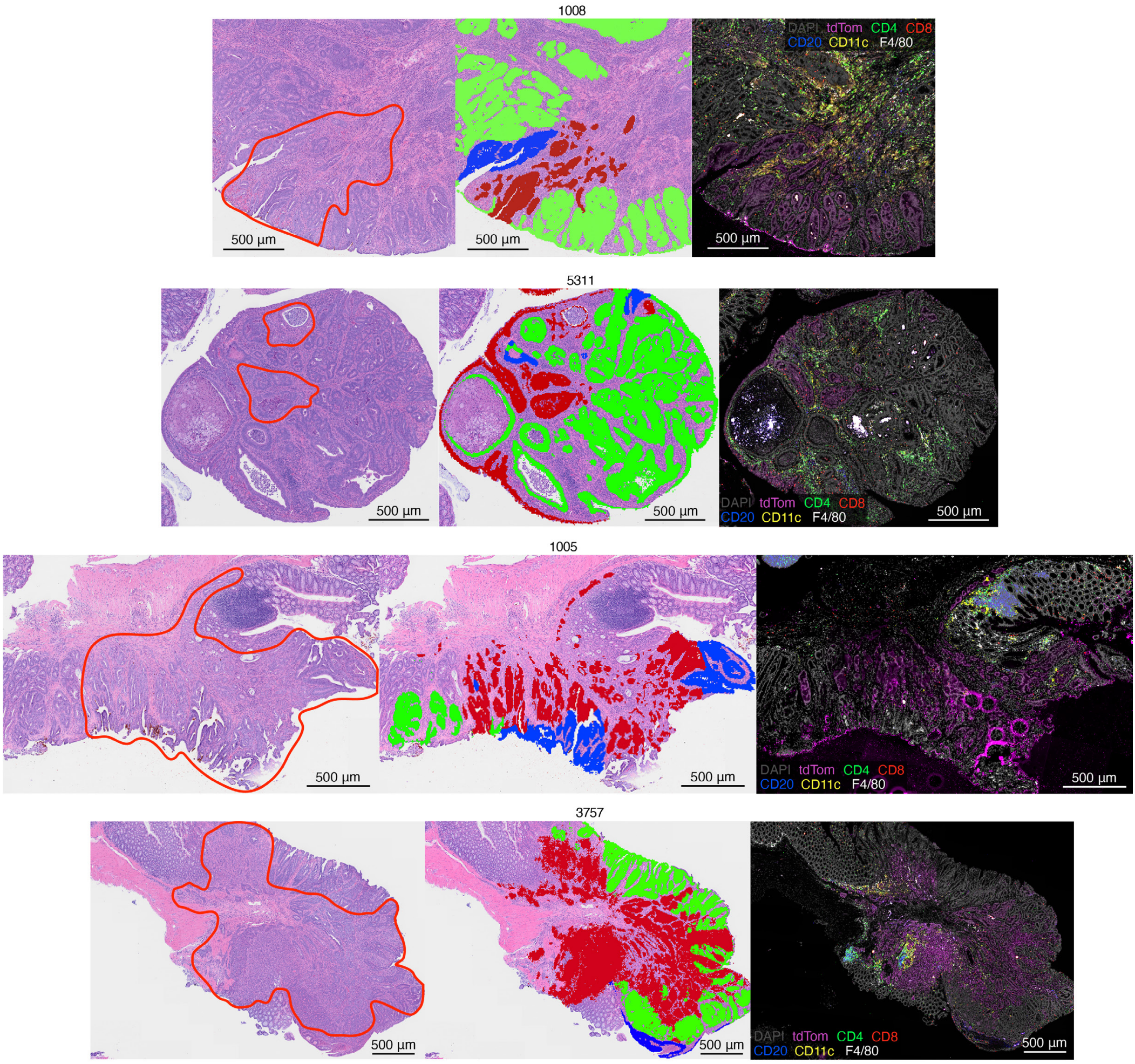
Spatial features of stepwise malignant progression in the mouse colon. H&E, Visium HD, and IF of serial sections of the indicated AtoKP specimens. Epithelial regions in the Visium HD data are annotated as A (green), AK (blue), and AKP (red) based on unbiased transcriptional clustering and comparison with serial-section RNA ISH for *Kras^LSL-G12D^* and *Trp53^flox^* recombination. Red outline = IMC (specimens 1008, 5311) or adenocarcinoma (specimens 1005, 3757).

**Supplementary Figure 4.**
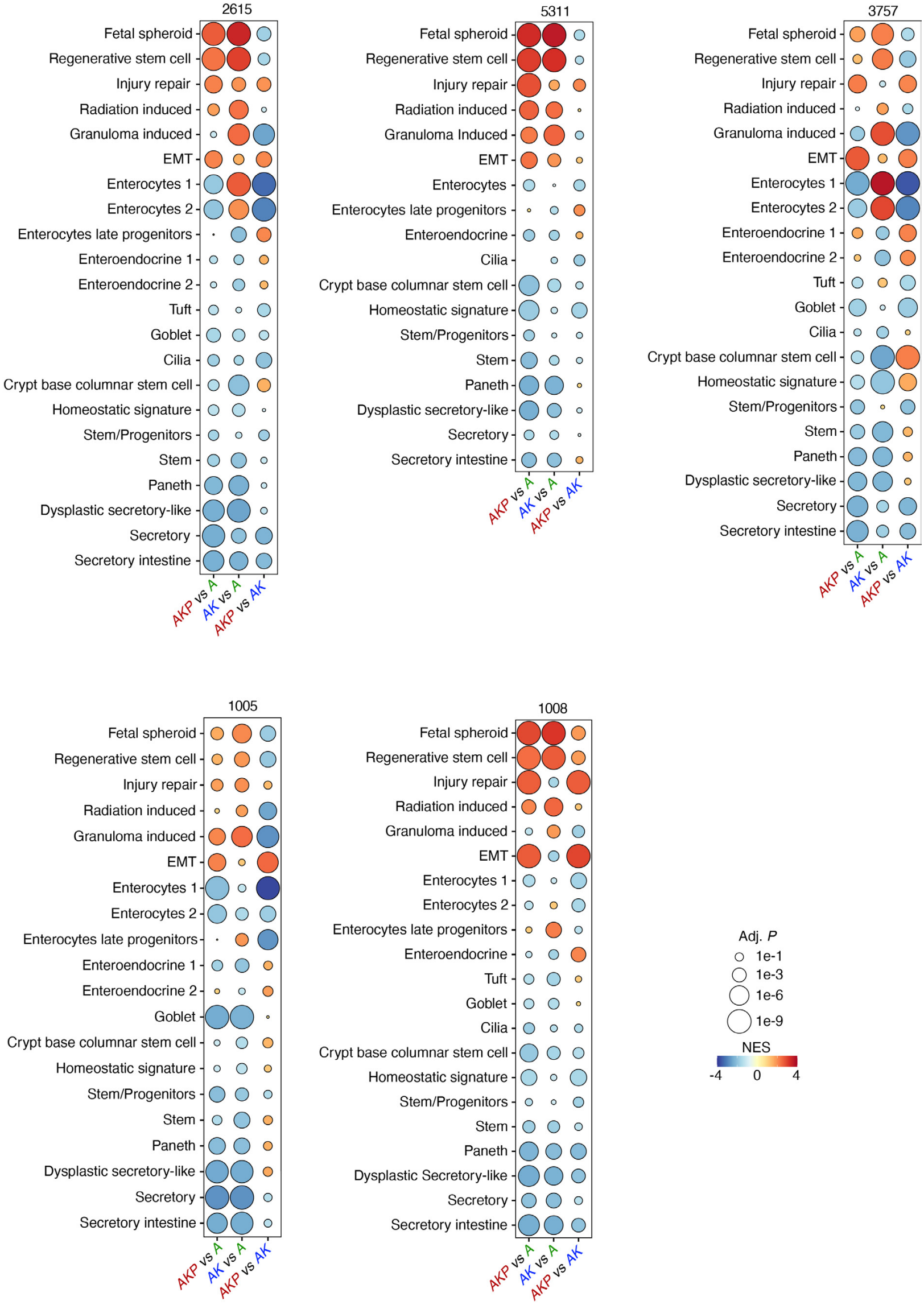
Stepwise progression is associated with homeostatic-to-regenerative epithelial reprogramming. GSEA for the indicated pairwise comparisons using Visium HD genotype-specific spots (Supp. Fig. 3) across the indicated AtoKP tumors. Gene sets comprise the full panel of epithelial programs evaluated, curated from previously defined homeostatic and wound-regenerative intestinal states.

**Supplementary Figure 5.**
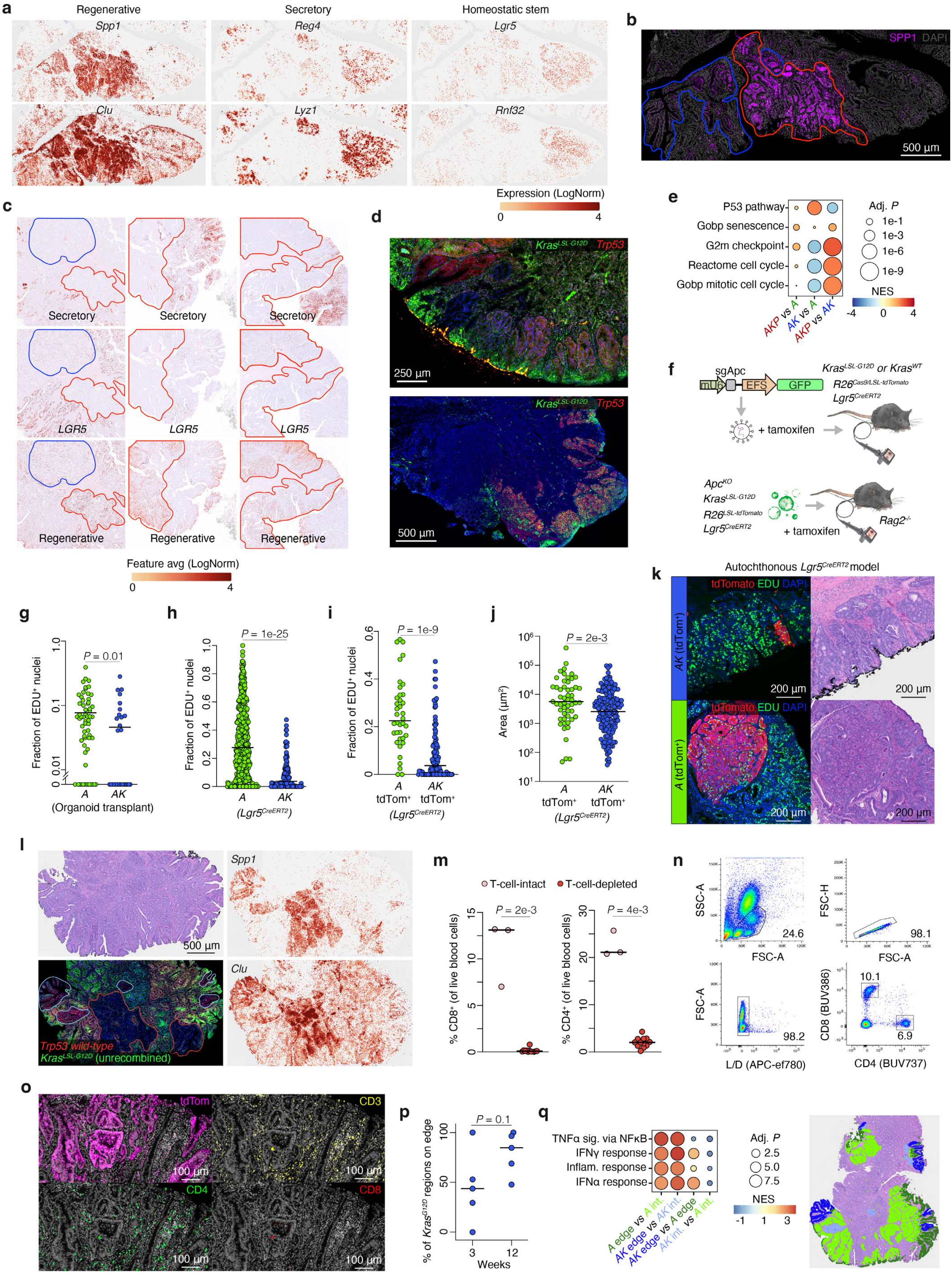
Regenerative programs and clonal fitness during malignant progression. **a**, Spatial expression of representative regenerative, secretory, and homeostatic stem cell genes in AtoKP specimen 2615. **b**, IF validation of SPP1 expression in 2615. Blue outline = AK, red outline = AKP. **c**, Spatial expression of deep crypt secretory cell genes (*REG4, SPINK4, DEFA5, DEFA6, RETNLB*), the homeostatic stem cell gene *LGR5*, and regenerative stem cell genes (*TACSTD2, MSLN, ANXA1, RBP1, AREG, EREG*) in human IMC specimens. Red outline = IMC, blue outline = HGD. **d**, RNA ISH showing recombination of *Kras^LSL-G12D^* and *Trp53^flox^* alleles in AtoKP IMC (top) and adenocarcinoma (bottom) specimens from Fig. 1g-h. **e**, GSEA for the indicated pairwise genotype comparisons and gene sets in AtoKP specimen 2615. **f**, Schematic of additional lentiviral autochthonous (top) and orthotopic organoid transplant (bottom) in vivo models of *Apc^KO^* colon polyps with inducible *Kras^G12D^* under control of a tamoxifen-inducible *Lgr5^CreERT^*^2^ allele. **g-i**, Fraction of EDU^+^ nuclei in A and AK tumor regions from the orthotopic organoid model (*n* = 4 tumors, 61 A and 30 AK regions) **(g)** and autochthonous stepwise inducible models **(h-i)** shown in (f), with intratumoral comparison of AK (tdTomato^+^) (*n* = 114) and A (tdTomato^−^) (*n* = 592) regions from 6 polyps (h) and intertumoral comparison of tdTomato^+^ regions from polyps in *Kras^LSL-G12D^* (*n* = 5 polyps, 166 regions) and *Kras^WT^* (*n* = 7 polyps, 53 regions) littermates (i). **j-k**, Size of tdTomato^+^ regions from (i) by IF **(j)** and representative tdTomato/EdU IF and H&E images **(k)**. **l**, H&E, RNA ISH, and Visium HD expression patterns of a continuously T-cell-depleted AtoKP polyp remaining uniformly low grade. Red outline = AKP, blue outline = AK. **m-n**, Flow cytometry quantification of CD8^+^ and CD4^+^ T cells in blood of T-cell-intact and T-cell-depleted mice with AtoKP tumors **(m)** and gating strategy **(n)**. **o**, IF of the luminal border of a continuously T-cell-depleted AtoKP polyp showing retention of CD3^+^ and CD4^+^ cells. **p**, Percent of AK regions localized to the luminal edges of continuously T-cell-depleted AtoKP polyps at 3- and 12-weeks post-recombination. **q**, GSEA of inflammatory gene sets for the indicated genotype and spatial (edge versus internal) comparisons of a T-cell-depleted AtoKP polyp. *P* values: Wilcoxon rank-sum test (g-j,m,p).

**Supplementary Figure 6.**
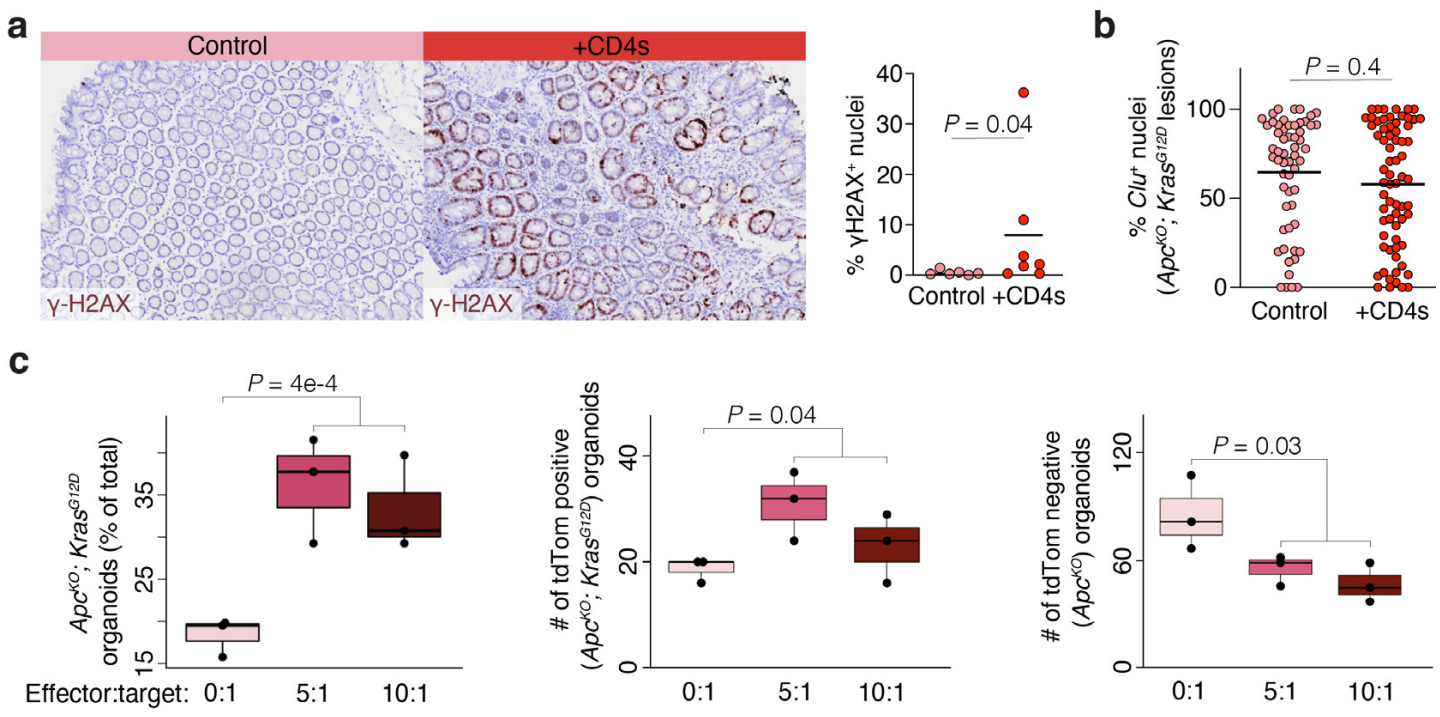
Cooperativity between T-cell-inflammation and *Kras^G12D^* oncogenicity. **a,** Representative γ-H2AX immunohistochemistry of normal colon regions and quantification of % positive epithelial nuclei from *Rag2^−/-^* mice transplanted with AtoK organoids, with and without CD4 T-cell transfer (*n* = 6 control, *n* = 7 CD4 transfer). **b**, Quantification of percent *Clu*^+^ nuclei (RNA ISH) in the same AK regions and tumors in Fig. 5l-n. **c**, Independent validation of organoid competition assay with T-cell co-culture (Fig. 5o-q) using activated C57Bl/6 CD8 T cells and manual quantification of total area ratio and number of A and AK organoids. *P* values: Wilcoxon rank-sum test (a-b), Student’s t-test (c).

**Supplementary Figure 7.**
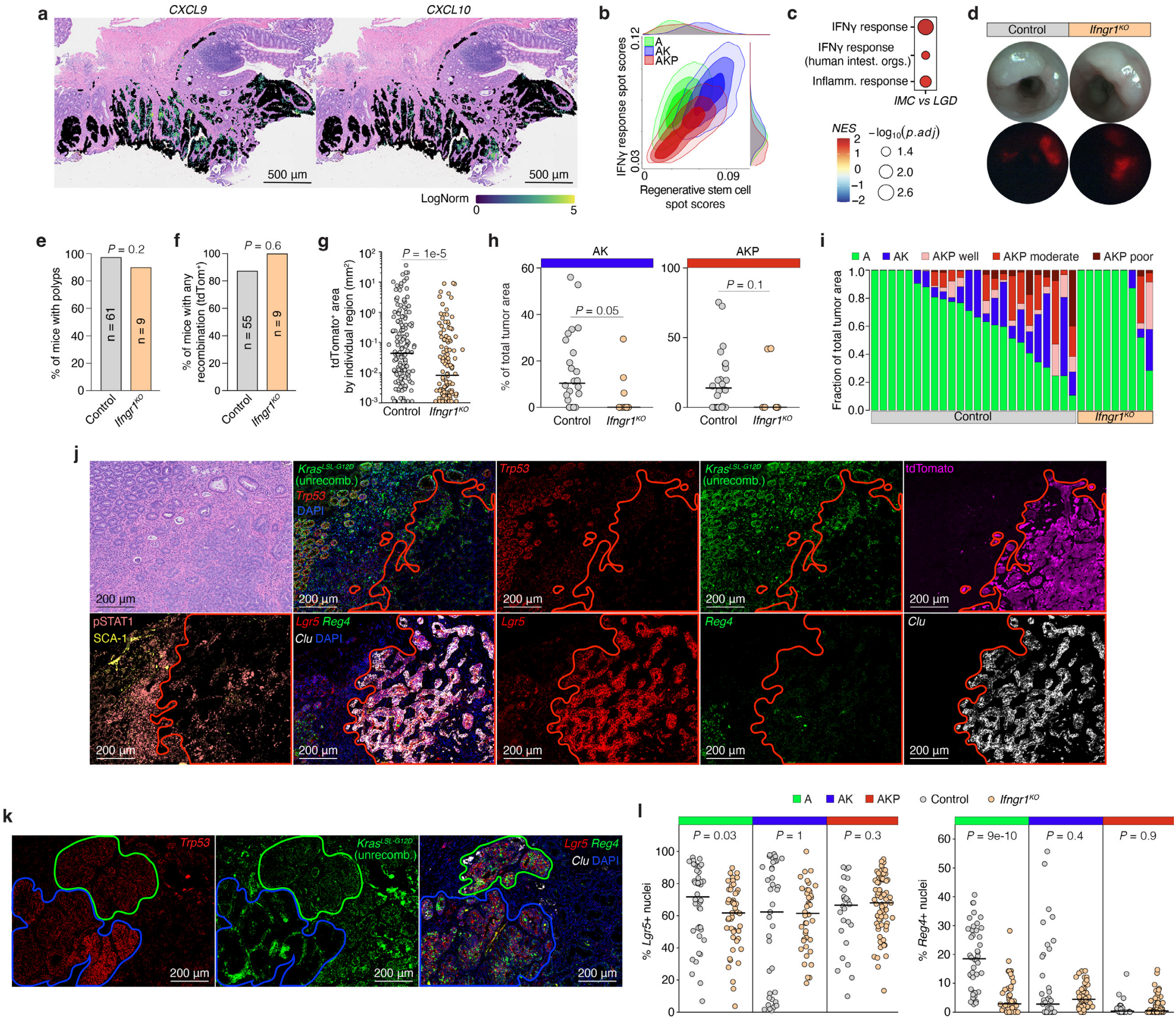
Spatial characterization and functional interrogation of IFNγ signaling during malignant progression. **a,** Visium HD spatial expression of *Cxcl9* and *Cxcl10* in the AtoKP tumor shown in Fig. 6a. **b**, Density distributions of Regenerative Stem Cell versus IFNγ Response gene set UCell scores across epithelial Visium HD spots from A, AK and AKP regions of all immune competent AtoKP tumors (*n* = 5). **c**, GSEA of differentially expressed genes between IMC versus LGD epithelial spots for the indicated inflammatory gene sets in human specimen NH2847. **d**, Representative colonoscopy brightfield and fluorescence images of AtoKP adenomas at day 4 post-treatment with TMP/tamoxifen in control (*Olfr102*)- and *Ifngr1*-targeted mice. **e-f**, Quantification of adenoma formation **(e)** and initial recombination efficiency **(f)**. **g**, Stereoscope image-based quantification of areas of individual recombined (tdTomato^+^) regions in tumors from Fig. 6j. **h**, AK and AKP fraction of total tumor area in tumors from Fig. 6k. **i**, Fraction of A, AK, and AKP regions (separated by well-, moderate-, and poorly-differentiated) in all profiled control and *Ifngr1*-targeted tumors. **j**, Representative *Ifngr1*-targeted tumor containing AKP (red outline) region, with H&E, *Kras^LSL-G12D^* and *Trp53* RNA ISH, tdTomato IF, pSTAT1 and SCA-1 IF, and *Lgr5*, *Reg4*, and *Clu* RNA ISH. **k**, Individual *Trp53* and *Kras^LSL-G12D^* RNA ISH stains and merged *Lgr5*, *Reg4*, and *Clu* RNA ISH for tumor in Fig. 6m. **l**, Quantification of percent *Lgr5*^+^ and *Reg4^+^* nuclei (RNA ISH) in individual regions of the indicated genotypes from tumors in Fig. 6k. *P* values: Fisher’s exact test (e-f), Wilcoxon rank-sum test (g-h,l).

## METHODS

### Human colorectal intramucosal carcinomas

Deidentified FFPE colorectal polyp specimens were obtained from the Northwell Health Biospecimen Repository under IRB-24-19. Specimens were selected following review by a gastrointestinal pathologist to identify lesions containing intramucosal carcinoma (IMC) and/or high-grade dysplasia (HGD) surrounded by low-grade dysplasia (LGD). These were sectioned by the Northwell Health Clinical Pathology Laboratory, and regions of distinct histological grade were annotated by a gastrointestinal pathologist on digital scans of H&E-stained sections. Serial sections were processed for targeted DNA sequencing, spatial transcriptomics and cyclic IF. Patient and experimental metadata for these specimens are provided in **Supp. Table 1**.

### Genetic analysis of human colorectal intramucosal carcinomas

Genomic DNA was isolated from FFPE tissue sections (QIAamp DNA FFPE Advanced kit) and dsDNA quantified (Invitrogen Quant-iT PicoGreen). Targeted DNA sequencing of FFPE specimens was performed at Memorial Sloan Kettering Cancer Center using MSK-IMPACT, a hybridization capture-based sequencing assay targeting 505 cancer-associated genes, as previously described^55^. Variant calling, filtering and annotation were performed using the Argos pipeline (v.1.0.6) (https://github.com/mskcc/argos-cwl/). Variants were called against a pooled normal reference and filtered for potential germline variants using the Exome Aggregation Consortium (ExAC) database. Copy number alterations were not reported given the absence of patient-matched normal DNA. Subsequent analyses focused on established CRC driver genes, with variant oncogenicity assessed using OncoKB^56^ . Somatic variants reported by the Argos pipeline are included in **Supp. Table 2**.

For regional profiling, areas of normal colonic epithelium, LGD, HGD and IMC, as annotated by a gastrointestinal pathologist, were microdissected from FFPE sections for DNA extraction, PCR amplification, and Sanger sequencing. Variants selected for regional profiling included those identified by MSK-IMPACT and classified as oncogenic or likely oncogenic by OncoKB, as well as additional variants lacking these classifications but occurring in established CRC driver genes (e.g., *APC)*. Putative clonal relationships were reconstructed manually based on relative variant allele fractions (VAFs) obtained by MSK-IMPACT and variant to reference nucleotide peak ratios in Sanger sequencing chromatograms **(Supp. Table 3)**. The highest VAFs among established oncogenic mutations in each specimen (most frequently in *APC*) were used as approximate benchmarks for clonal representation. Reconstructed phylogenetic trees represent inferred clonal relationships and histories of driver mutation acquisition rather than definitive phylogenies.

### Mice

Mice were maintained at Cold Spring Harbor Laboratory (CSHL) under a 12-h light-dark cycle with ad libitum access to food and water. *Kras^LSL-G12D 57^*, *Trp53^flox^* ^58^, *R26^Cas9–2A-GFP^* ^59^, *R26^LSL-tdTomato^* (Ai14)^60^, *Rag2*^−/− 61^, *OT-1* ^45^, *Lgr5^CreERT^*^2 62^, and *Villin^CreERT^*^2 63^ mice were maintained on a C57BL/6 background. *Epcam^dd-ERT^*^2^*^−CreN^* mice were generated for this study as described below. Approximately equal numbers of male and female mice aged 6-12 weeks were used at experimental initiation. All animal procedures were approved by the CSHL Institutional Animal Care and Use Committee (protocol #2023-1265) and conducted in accordance with the NIH Guide for the Care and Use of Laboratory Animals.

### *Epcam* split-Cre knock-in allele

Generation and validation of the *Epcam^dd-ERT^*^2^*^−CreN^* allele are described in detail in a companion manuscript (included in the supplementary material for reviewers). Briefly, C57Bl/6J *Kras^LSL-G12D/+^*; *Trp53^flox/flox^*; *R26^LSL-tdTomato/LSL-tdTomato^* mouse embryonic stem cells (mESCs) were derived from E3.5 blastocysts and maintained on mouse embryonic fibroblast feeders in KnockOut DMEM supplemented with 15% FBS, non-essential amino acids, 2 mM glutamine, 0.1 mM β-mercaptoethanol, penicillin–streptomycin, LIF (1,000 U ml⁻¹), CHIR99021 (3 μM) and PD0325901 (1 μM). Genotypes were confirmed by PCR and developmental potential assessed by blastocyst injection.

For CRISPR-assisted targeting of the *Epcam* locus, mESCs were transfected with plasmids encoding an *Epcam*-targeting sgRNA and enhanced-specificity Cas9, together with the *Epcam-IRES-ddERT2-CreN* targeting construct, using Lipofectamine 2000 (Thermo Fisher Scientific). Cells were selected with blasticidin (6 μg ml⁻¹) for 2 days, replated at low density and clonally expanded. Correct integration was confirmed by PCR across both homology arms and Southern blotting using 5′ external, 3′ external and internal probes following MfeI-HF digestion of genomic DNA. Correctly targeted clones were used to generate chimeric mice by blastocyst injection, which were subsequently bred to establish germline transmission of the targeted allele, as confirmed by PCR genotyping.

### Lentiviral constructs

The lentiviral vector hU6-BsmBI-filler-BsmBI-UCOE-EFS-CreC was generated by Gibson assembly of PCR amplicons of the human U6 promoter and sgRNA cloning cassette, a ubiquitous chromatin opening element (UCOE; Addgene, 186711) and EFS-driven C-terminal gp41-1 intein-CreC^30^. Two sgRNAs were cloned simultaneously into this vector by digestion with Esp3I (a BsmBI isoschizomer) and Gibson assembly with a PCR amplicon of the mouse U6 promoter, generated using forward and reverse primers containing sgRNA1-scaffold and sgRNA2 sequences, respectively. Final lentiviral vectors contained an sgRNA targeting *Apc* (5’-GTCTGCCATCCCTTCACGTT-3’) and a second sgRNA targeting either the neutral control gene *Olfr102* (5’-GCATCTTTGGCAGTGTCACAG-3’) or *Ifngr1* (5’-GGCTCGGAGAGATTACCCGA-3’). Vector sequences were confirmed by whole-plasmid sequencing (Plasmidsaurus) **(Supp. Table 4)**.

### Lentivirus production

Lentivirus was produced as previously described^64^ using suspension-adapted SJ293T cells^65^ maintained in serum-free conditions using FreeStyle 293 Expression Medium supplemented with 20% LV-MAX Production Medium (Thermo Fisher Scientific). Cells were transfected with lentiviral and packaging plasmids (psPAX, pMD2.G) using polyethyleneimine. Viral supernatants were collected 48 h after transfection, filtered and concentrated by ultracentrifugation as previously described^28,66^. Concentrated lentivirus was resuspended in Opti-MEM and stored at -80 °C. Functional viral titers were determined using Green-Go-CreN Cre-inducible GFP reporter cells, generated by infection of Green-Go cells^66^ with a lentivirus expressing CreN-N-terminal gp41-1 intein^30^ and the BSD resistance gene with subsequent blasticidin selection.

### Autochthonous models of stepwise progression

Focal adenomas were induced in the distal colons of *Kras^LSL-G12D^*; *Trp53^flox/flox^*; *R26^Cas9–2A-GFP^*/*^LSL-tdTomato^*; Epcam*^dd-ERT^*^2^*^−CreN^* (AtoKP split-Cre), Kras*^LSL-G12D^*; Trp53*^+/flox^*; R26*^Cas9–2A-GFP^*^/^*^LSL-tdTomato^*; Lgr5*^CreERT^*^2^*^−CreN^* (AtoK Lgr5*^CreERT^*^2^), and Kras*^LSL-G12D^*; Trp53*^+/flox^*; R26*^Cas9–2A-GFP^*^/^*^LSL-tdTomato^*; Villin*^CreERT^*^2^*^−CreN^* (AtoK Villin*^CreERT^*^2^) mice by colonoscopy-guided submucosal injection of lentivirus^27,28,41^. Dual sgRNA (*sgApc* plus *sgOlfr102* or *sgIfngr1*) and C-terminal gp41-1 intein-CreC-expressing lentivirus was used in AtoKP split-Cre mice. *sgApc* and GFP-expressing lentivirus was used in AtoK *Lgr5^CreERT^*^2^ and *Villin^CreERT^*^2^ mice. ∼100 μl of lentiviral suspension (30,000 functional transducing units μl⁻¹) was delivered per injection, with two submucosal blebs generated per mouse. Tumor formation and progression were monitored longitudinally using a Karl Storz colonoscopy system with brightfield and red/green fluorescence imaging^41^ . Following confirmation of progressively growing adenomas by colonoscopy at ∼8-12 weeks post-initiation, recombination of Cre-inducible alleles was induced by oral gavage of tamoxifen (2 mg in 100 μl corn oil) and intraperitoneal injection of trimethoprim (5 mg in 50 μl DMSO) for four consecutive days in AtoKP split-Cre mice, or one tamoxifen dose in AtoK *Lgr5^CreERT^*^2^ and *Villin^CreERT^*^2^ mice. Initial recombination and subsequent clonal expansion were assessed in independent cohorts of mice collected at the indicated time points after induction of recombination. Colons were removed, flushed, opened longitudinally and imaged by brightfield and fluorescence stereomicroscopy before overnight fixation in 10% neutral buffered formalin and histological processing.

### T-cell depletion

CD4 and CD8 T cells were depleted by weekly intraperitoneal injection of 400 μg each of anti-CD4 (clone GK1.5) and anti-CD8α (clone 2.43) (Ichorbio), commencing on the day of lentiviral tumor induction and continuing until experimental endpoint. Depletion efficiency was assessed by periodic flow cytometric analysis of peripheral blood lymphocytes, including at experimental endpoint, using viability dye (Ghost Dye Red 780) and antibodies against CD4 and CD8, and IF staining of colonic lymphocytes using antibodies against CD3, CD4 and CD8 **(Supp. Fig. 5m-o)** (see Reporting Summary).

### Colitis model of stepwise progression

Previously established mouse colon organoids harboring CRISPR-Cas9-mediated *Apc* knockout (*Apc^KO^*) and *Kras^LSL-G12D^*, *Rosa26^LSL-tdTomato^* and *Lgr5^CreERT^*^2^ alleles^27^ were maintained in minimal media (Advanced DMEM/F12, B-27, GlutaMAX, penicillin-streptomycin) as 20-μl domes comprising 80% Matrigel (Corning) and 20% minimal media. Intact, unrecombined organoids were liberated from Matrigel using Dispase and prepared for injection as previously described^41^ . Whole organoids were transplanted into *Rag2^−/-^* mice by colonoscopy-guided injection at ∼10^6^ total cells, determined by TrypLE Express dissociation and single cell counting of a small fraction of the preparation. Adenoma formation was confirmed by colonoscopy 2-weeks post-transplantation.

Naive CD4 T cells were isolated from the spleens and mesenteric lymph nodes of C57Bl/6 mice by negative selection using the MojoSort Mouse CD4 Naïve T Cell Isolation Kit (BioLegend). Mice received 10^6^ CD4 T cells or vehicle (PBS) by intraperitoneal injection at two weeks post-transplant of organoids, and three days later received a single dose of ∼2 mg tamoxifen in corn oil by oral gavage to induce recombination of *Kras^LSL-G12D^* and *R26^LSL-tdTomato^*. Initial recombination was assessed by fluorescence colonoscopy 4 days later. Mice were weighed twice weekly and sacrificed 49 days after T-cell transfer. EdU (1 mg per mouse; Setareh Biotech) was administered intraperitoneally 2 h before euthanasia. Tumors were imaged by brightfield and fluorescence stereomicroscopy and subsequently processed for histological analysis.

### T-cell-organoid co-culture

Total CD4 and CD8 T cells were isolated from the spleens and mesenteric lymph nodes of C57Bl/6 mice by negative selection using MojoSort isolation kits (BioLegend) and activated by plate-bound anti-CD3 (clone 145-2c11, 1 μg/mL) for 3 hours before adding anti-CD28 (clone 37.51, 5 μg/mL) and IL-2 (10 ng/mL) to the media and incubating overnight at 37 °C, with subsequent passaging and use at day 3 or 4. OT-1 cells from spleens and mesenteric lymph nodes were activated with 1 μM SIINFEKL peptide (Anaspec), followed by CD8 purification, expansion, and use at day 3 or 4, as previously described^41^. To establish *Apc^KO^*; *Kras^G12D^* (AK) organoids, unrecombined *Apc^KO^*; *Kras^LSL-G12D^*; *Rosa26^LSL-tdTomato^*; *Lgr5^CreERT^*^2^ (A) organoids^27^ were treated with 1 μM 4-hydroxytamoxifen for 4 days and sorted for tdTomato expression by fluorescence-activated cell sorting (FACS). A and AK organoids were dissociated into single cells using TrypLE Express, mechanical trituration and DNase I treatment, filtered through a 40-μm cell strainer and combined at a 9:1 ratio. A total of 2,500 organoid cells per well were plated in black-walled 96-well plates in 100 μl of minimal media containing 10% Matrigel, with or without activated T cells at the indicated effector-to-target ratios. tdTomato (AK organoids) and GFP (all organoids) fluorescence measurements were obtained using an EnVision 2105 multimode plate reader (PerkinElmer) on day 3. Relative representation of AK cells was calculated from the ratio of tdTomato to GFP fluorescence.

### Histology and immunofluorescence

Mouse colon tumors were fixed overnight in 10% neutral buffered formalin at room temperature, transferred to 70% ethanol, paraffin-embedded and sectioned. For conventional IF, sections were deparaffinized and rehydrated, followed by heat-induced antigen retrieval in Tris-EDTA buffer (10 mM Tris, 1 mM EDTA, 0.05% Tween-20, pH 9.0) using a pressure cooker for 10 min at low pressure. Sections were blocked in 2.5% normal horse serum for 30 min and incubated with primary antibodies for 1 h at room temperature or overnight at 4 °C. Alexa Fluor-conjugated secondary antibodies (1:1,000) and DAPI were applied for 1 h at room temperature. Slides were mounted using ProLong Gold Antifade Mountant (Invitrogen) and imaged using an Olympus VS200 slide scanner.

### Cyclic immunofluorescence

Cyclic IF of human and mouse FFPE tissue sections was performed using the Lunaphore COMET (Bio-Techne) automated staining and imaging platform. Sections underwent deparaffinization and heat-induced antigen retrieval using a PT Module (Epredia) at 102 °C for 60 min. Each staining cycle comprised baseline autofluorescence imaging, primary antibody incubation (4 min), secondary antibody and DAPI incubation (2 min), fluorescence imaging, antibody elution (2 min) and quenching (30 s). Exposure times were 25 ms for DAPI, 250 ms for TRITC and 400 ms for Cy5. Autofluorescence subtraction was performed using Horizon Viewer (v.2.5.0.0, Lunaphore), and images were exported in OME-TIFF format for downstream analysis. Antibodies, dilutions and cyclic IF staining assignments for mouse and human specimens are provided in **Supp. Tables 5-6**.

### RNA in situ hybridization

RNA in situ hybridization (ISH) was performed using the RNAscope Multiplex Fluorescent V2 Assay (Bio-Techne). Combined RNA ISH and IF were performed using the Integrated Co-Detection Workflow according to the manufacturer’s instructions. Following deparaffinization, sections were treated with hydrogen peroxide for 10 min. Co-detection target retrieval was performed for 15 min in a pressure cooker at low pressure. Primary antibodies were incubated for 1 h at room temperature, followed by post-fixation in 10% neutral buffered formalin for 30 min and Protease Plus treatment for 30 min at 40 °C. Following RNA hybridization and signal amplification, RNA probes were developed with TSA Vivid dyes (Bio-Techne 323271, 323272, and 323273). Sections were counterstained with DAPI and mounted using ProLong Gold Antifade Mountant.

To assess recombination of conditional alleles, the puromycin resistance gene in the LSL cassette of the *Kras^LSL-G12D^* allele was detected with the RNAscope probe B-S.alboniger-Puromycin (561731, C1) and developed with TSA Vivid 520 (323271), with loss of signal indicative of *Kras^G12D^* activation. *Trp53* was detected with RNAscope probe Mm-Trp53-O1-C3 (513001-C3, C3) and developed with TSA Vivid 570 (323272). Both probes were co-stained with an RFP/tdTomato antibody (polyclonal rabbit, Rockland 600-401-379, 1:800), which was detected with an anti-rabbit Alexa Fluor 647 secondary antibody (Thermo Fisher Scientific A32733TR, 1:500). Epithelial stem cell markers were detected with RNAscope probes Mm-Lgr5 (312171, C1), Mm-Clu-C2 (427891-C2, C2), and Mm-Reg4-C3 (409601-C3, C3) and developed with TSA Vivid 520 (323271), 570 (323272), and 650 (323273), respectively.

Mutant *KRAS^G12V^* transcripts were detected in human FFPE tissue using the BaseScope Red assay with a mutation-specific 1ZZ probe (Bio-Techne, 705551), according to the manufacturer’s instructions. Following deparaffinization, hydrogen peroxide treatment, target retrieval and protease digestion, sections were hybridized with the probe for 2 h at 40 °C. Following signal amplification, sections were developed with Fast Red and counterstained with Gill’s hematoxylin. For RNAscope and BaseScope assays, sections were imaged with an Olympus VS200 slide scanner.

### Stereoscopic imaging and quantification

Gross tissue and colon tumors were imaged in brightfield and fluorescence channels using a Zeiss SteREO Discovery.V8 stereomicroscope. Recombined (tdTomato^+^) tumor regions were annotated manually or by fluorescence intensity-based segmentation using Fiji (ImageJ2 v.2.14.0), QuPath (v.0.5.1) or Visiopharm (v.2026.02.3). Segmentation thresholds were applied uniformly within each imaging session, which comprised approximately equal numbers of samples across experimental arms, and adjusted as needed between sessions to account for technical variability in fluorescence signal acquisition despite identical acquisition settings. Recombination was quantified either as the total area of tdTomato^+^ regions, or as integrated tdTomato fluorescence intensity (area multiplied by mean pixel intensity). The latter was used only for analyses in which all samples were imaged within a single session. Areas were calculated using the mm ruler included in each image.

### Whole-slide image analysis

Genetic and histopathological characterization of tumor regions was performed using serial sections stained by H&E and RNA ISH for puromycin (encoded within the unrecombined *Kras^LSL-G12D^* stop cassette) and *Trp53*. Tumor regions were classified as A (neither allele recombined), AK (*Kras^LSL-G12D^* recombined), AP (*Trp53* recombined) or AKP (both alleles recombined) based on loss of the corresponding RNA ISH signals. Histological classification of tumor regions was performed in consultation with a gastrointestinal pathologist, including annotation of regions of low-grade dysplasia and intramucosal carcinoma and subclassification of AKP regions as glandular, infiltrative, or mesenchymal-like. Glandular regions comprised well-differentiated tubular glands, whereas infiltrative regions exhibited irregular, angulated glands, narrow cords, small cell clusters, or individual tumor cells. Mesenchymal-like regions exhibited poorly differentiated, solid histology and largely stromal localization, and were distinguished by positive tdTomato staining and complete loss of EPCAM staining by IF.

For quantification of cellular phenotypes within genetically distinct tumor regions, whole-slide images were analyzed using Visiopharm (v.2026.02.3). Nuclei were segmented using a U-Net-based model trained on manually annotated DAPI images representing distinct nuclear morphologies. Segmentation performance was assessed across tissue sections by comparison with manual annotations. Genotype annotations were transferred to corresponding serial sections stained for EdU, epithelial, or immune markers by IF. Nuclear detection parameters were adjusted by staining batch, and marker positivity thresholds were established for individual slides by visual assessment of channel-specific intensity distributions using the Visiopharm Phenoplex module. The fraction of marker-positive nuclei was calculated within each genotype-annotated region.

### Spatial transcriptomic profiling

FFPE tissue sections (5 μm) were H&E-stained and imaged at 20× magnification using an Olympus VS200 slide scanner. Destaining and decrosslinking were performed according to the Visium HD FFPE Tissue Preparation Handbook (10x Genomics, CG000684). Spatial transcriptomic profiling was performed using the Visium HD assay (10x Genomics; PN-1000466 for human and PN-1000667 for mouse), according to the manufacturer’s instructions (CG000685), with incorporation of add-on probes for mouse specimens (CG000621). Libraries were sequenced on an Illumina NextSeq 2000 to a minimum depth of 300 million reads per capture area. Spatial mapping of probe-derived reads and alignment with H&E images were performed using Space Ranger (v.3.1.2 or v.4.0.1).

### Spatial transcriptomic data processing and clustering

Four human colorectal specimens (NH2847, NH2848, NH2926 and NH2928) across two sequencing batches were analyzed. Epithelial and non-epithelial compartments were separated based on transcriptional clusters generated by Space Ranger k-means clustering. Data were combined using SpatialExperiment)^67^ (v.1.19.1), excluding spots with ≤10 total counts and genes detected in ≤100 spots. For spatially informed clustering, 2,000 highly variable genes were identified using Seurat)^68^ (v.5.1.0), and counts were normalized to the median library size using relative count normalization. Spatial neighborhood features were computed using BANKSY^24^ (v.1.5.4; *k* = 18 nearest neighbors), followed by principal component analysis (PCA; λ = 0.2, 20 principal components). Harmony (v.1.2.3) was used to correct for patient- and batch-associated variation. UMAP dimensionality reduction and clustering were performed on Harmony-corrected embeddings using BANKSY, with a clustering resolution of 0.3 selected for downstream analyses. For analyses outside BANKSY, data were normalized using Seurat (NormalizeData, default parameters).

Five mouse AtoKP tumors (2615, 3757, 5311, 1005 and 1008) across two sequencing batches were analyzed using Seurat. Spots with ≤50 total counts and genes with ≤100 total counts were excluded. Data were normalized and scaled, and PCA was performed using 2,000 highly variable genes. Shared nearest-neighbor graphs were constructed using the first 20 principal components, followed by Louvain clustering. Sample-specific clustering resolutions (0.08, 0.6, 0.5, 1.0 and 0.1, respectively) were selected to distinguish tumor, normal epithelial and stromal compartments. Tumor epithelial regions were annotated by genotype (A, AK, and AKP) in Loupe Browser (10x Genomics) using corresponding multiplex RNA ISH/IF images of serial sections. tdTomato IF was used to broadly delineate recombined tumor regions. Specific genotypes were assigned based on RNA ISH for puromycin (encoded within the unrecombined *Kras^LSL-G12D^* stop cassette) and *Trp53*. Genotype-annotated epithelial spots from all tumors were combined for downstream analyses. Sample-specific cluster selections and processing parameters for mouse and human tumors are provided in **Supp. Table 7**.

### Spatial transcriptomic immune cell annotation

Cell-type deconvolution of human Visium HD 8 × 8 μm bins was performed using spacexr^69^ (v.2.2.1) with a publicly available Chromium Flex single-cell transcriptomic dataset of human CRC and adjacent normal tissues^25^, selected for its use of FFPE tissue and the same probe-based gene expression profiling chemistry as Visium HD. Bins containing ≥100 unique molecular identifiers were analyzed in doublet mode using a modified implementation optimized for high-definition spatial transcriptomic data (https://github.com/dmcable/spacexr/pull/206). Downstream analyses were restricted to primary cell-type assignments from bins classified as singlet, doublet_certain or doublet_uncertain.

Bins assigned as CD4 T cells or Proliferating Immune II cells expressing *CTLA4*, *IL2RA* or *FOXP3* were classified as regulatory T cells. Remaining Proliferating Immune II bins were assigned as proliferating CD4 T cells (*CD3D, CD3E, TRAC, IL7R, LTB, CD4*), CD8 T cells (*CD3D, CD3E, TRAC, CD8A, CD8B*) or B cells (*CD79A, CD79B, MS4A1, CD74, BANK1*) according to the highest lineage-specific module score (Seurat, AddModuleScore). Plasma cell populations were classified as IgA- or IgG-expressing based on relative *IGHA* and *IGHG* expression.

### Spatial transcriptomic data analyses

Differential gene expression analysis was performed using Seurat (FindMarkers, default parameters). Genes ranked by average log2 fold-change were used for gene set enrichment analysis (GSEA) with clusterProfiler^70^ (v.4.12.6; minimum gene set size of five, 100,000 permutations). To minimize contributions from non-epithelial transcripts in epithelial analyses, significantly differentially expressed genes enriched in non-epithelial versus epithelial compartments (log2 fold-change > 1) and plasma cell markers obtained from PanglaoDB^71^ were excluded, with exceptions made for genes within established signatures of colonic epithelial cell states and epithelial inflammatory and injury response programs **(Supp. Tables 8-10)**.

Gene sets were obtained from published studies and the Hallmark, Gene Ontology, BioCarta, Reactome and ImmPort databases **(Supp. Table 11-14)**. Where applicable, mouse-human orthologues were mapped using babelgene (v.22.9). Gene set enrichment scores were calculated for individual spatial bins using UCell^72^ (v.2.8.0), applying the same gene exclusions for epithelial analyses.

Spatial proximity between epithelial and stromal clusters was assessed by calculating Euclidean distances from each stromal spot to its nearest epithelial neighbors within each epithelial cluster using RANN (v.2.6.2). Distances to the 500 nearest neighbors were used for visualization. Analogous analyses were performed to quantify distances between chemokine-expressing spots (detectable transcript counts) and individual spatial clusters. Plasma cell populations were assigned to IMC or LGD niches according to the smaller mean Euclidean distance to the 20 nearest epithelial spots of each corresponding histological grade (FNN, v.1.1.4.1, get.knnx). Spatially variable genes were identified by Moran’s I analysis using spdep^73^ (v.1.4.2), with inverse-distance weighting of a 20-nearest-neighbor spatial graph. One-sided *P* values were adjusted for multiple comparisons using the Benjamini-Hochberg procedure.

Chemokine-expressing hotspots were identified independently for *CXCL9*, *CXCL10*, and *CXCL11*. Spots with normalized expression at or above the 25th percentile of non-zero expression values were classified as candidate hotspots and retained if ≥5% of their 100 nearest neighbors were also candidates. Non-hotspot spots within 50 μm of a hotspot were classified as neighboring, and all remaining non-hotspot spots as non-neighboring. Nearest-neighbor analyses were performed using RANN.

Cluster markers were identified using Seurat (FindAllMarkers). Heatmaps of intestinal homeostatic stem cell, secretory, and regenerative stem cell programs were generated using the most differentially expressed genes within the corresponding gene sets **(Supp. Table 15)**. Data were visualized using ComplexHeatmap (v.2.20.0) and ggplot2 (v.3.5.2).

### Bayesian modeling of carcinoma incidence

To determine whether carcinoma incidence in T-cell-depleted AtoKP mice was lower than expected given the extent of initial recombination, we modeled malignant transformation as a Poisson process with a constant event rate (θ) per unit initial recombined tumor area (*A*). Carcinoma incidence was treated as a binary outcome per adenoma, as independently arising carcinomas may coalesce and cannot reliably be distinguished by histology alone. The probability of an adenoma developing at least one carcinoma was thus given by 1 − exp(−θ*A*). Empirical distributions of initial recombined (tdTomato^+^) area per adenoma were obtained from T-cell-intact (*n* = 5 mice) and T-cell-depleted (*n* = 10 mice) cohorts collected 3-14 days after induction of progression-associated mutations, using the mean recombined area per adenoma for each mouse.

A uniform prior (Beta(1, 1)) was specified for the probability of carcinoma in T-cell-intact adenomas, yielding a Beta(7, 9) posterior distribution given the observed carcinoma incidence (6 of 14 adenomas) at 9-12 weeks after induction. For each posterior draw, θ was estimated numerically from the empirical distribution of recombined areas in T-cell-intact mice and applied to the corresponding distribution in T-cell-depleted mice to predict carcinoma incidence under the assumption of equivalent transformation rates per unit recombined area. Uncertainty in initial recombination measurements was incorporated by resampling mice with replacement within each experimental group. Posterior predictive distributions were calculated from binomial probabilities across 2 × 10⁶ posterior draws and bootstrap resamples, assuming conditional independence of adenoma outcomes. The one-sided posterior predictive *P* value was calculated as the probability of observing 18 or fewer carcinomas among 36 adenomas in T-cell-depleted mice.

### Statistics and reproducibility

Statistical analyses, data processing and plotting were performed using GraphPad Prism (v.11.0.0), Python (v.3.9.6; scipy v.1.18.0) and R (v.4.5.1; tidyverse v.2.0.0, ggbeeswarm v.0.7.3, and scales v.1.4.0). Statistical tests included paired and unpaired Student’s t-tests, Wilcoxon rank-sum tests, Fisher’s exact tests, Pearson’s and Spearman’s correlations, and a one-sided posterior predictive test. All statistical tests were two-sided unless otherwise indicated. Holm correction was applied for multiple comparisons where indicated. Horizontal lines in dot plots indicate medians, except Fig. 5c and Supp. Fig. 5g, where they indicate means. Statistical tests and sample sizes are specified in the figure legends. Statistical methods and software for spatial transcriptomic analyses are described in the dedicated Methods subsections above.

No statistical method was used to predetermine sample size. In studies with stepwise progression models, analyses of tumor progression were restricted to animals with colon tumors exhibiting detectable tdTomato fluorescence following induction of recombination, as assessed by colonoscopy or stereoscopic imaging. No other data were excluded from analyses. Animals were randomly assigned to experimental groups, and investigators were blinded to group allocation during imaging and quantification. All in vivo experiments were performed in at least two independent cohorts. No experiments failed to replicate.

## DATA AVAILABILITY

Visium HD spatial transcriptomic data generated in this study have been deposited in NCBI Gene Expression Omnibus (GEO) under accession number GSE333406 (reviewer #token: kfizqqoqpjwbvij) and will be publicly released prior to publication. MSK-IMPACT variant calls and corresponding variant allele fractions used in this study are provided in Supp. Table 2. Availability of raw sequencing data is subject to institutional and patient consent requirements. Previously published single-cell transcriptomic data used for Visium HD cell-type deconvolution are available under GEO accession number GSE280318. Gene sets, analytical gene filtering lists, and associated sample metadata are provided in the Supplementary Tables.

## CODE AVAILABILITY

All analyses were performed using open-source software and in-house scripts in R and Python, which are available from the corresponding author on request.

## ACKNOWLEDGEMENTS

This work was supported by grants and awards to P.M.K.W. from the National Cancer Institute (R01CA307963), the V Foundation for Cancer Research (V Scholar Award), the American Association for Cancer Research (Gertrude B. Elion Cancer Research Award), the Betty Ajces Trust, the Wasily Family

Foundation and the Don Monti Memorial Research Foundation. R.R. is a CPRIT Scholar in Cancer Research supported by grant RR250125. We thank the Cold Spring Harbor Laboratory Shared Resources, supported by the National Cancer Institute Cancer Center Support Grant (P30CA045508), particularly J. Preall, R. Rubino, P. Moody, Q. Gao and K. Milicich, for technical guidance and assistance. We thank Y. Ziemba, A. Rishi, S. Fox and the Northwell Health Biospecimen Repository for assistance in identifying and procuring archival human specimens. We are particularly grateful to R. Throm for sharing the SJ293T lentiviral production protocol before publication and assisting with its implementation in our laboratory, and to the Visiopharm team for technical support and training in the use of their image analysis software. We thank T. Jacks for supporting the development of the split-Cre mouse model during P.M.K.W.’s postdoctoral research and W. Freed-Pastor for inspiring us to make these models. We thank D. Tuveson, C. Vakoc, C. dos Santos and M. Egeblad for mentorship and scientific guidance, T. Tlsty for insightful feedback, K. Kloska for administrative support, and members of the Westcott, Beyaz and Vasciaveo laboratories and our colleagues at CSHL for valuable discussions.

## CONTRIBUTIONS

P.M.K.W., Y.Q., and A.C. conceived and designed the study. P.M.K.W acquired funding and supervised the research. P.M.K.W., Y.Q., A.C., and N.B. analyzed data and prepared figures. Y.Q. and A.C. established and optimized the stepwise progression models, building on D.Z.’s generation of the split-Cre knock-in allele and initial characterization. Y.Q. and A.C. performed in vivo experiments and associated histological and molecular characterization. Y.Q. led cyclic IF studies and developed image analysis pipelines. N.B. performed spatial transcriptomic analyses, with assistance from C.A. and A.V. A.C. and E.A. developed and performed organoid assays. S.D. and L.d.A. contributed to computational analyses and, together with O.E., R.B., L.S., and J.Z., in vitro experiments. N.P., E.A., Z.A., C.M., S.H., J.H. and J.R. assisted with colony maintenance, in vivo studies and downstream experiments. N.P., E.A. and S.H. microdissected and processed human specimens for sequencing. S.H. and A.L. performed BaseScope analyses. S.N. contributed to model development and lentiviral vector design. C.R. and J.P. contributed to the design and execution of cyclic IF and spatial transcriptomic profiling experiments. S.G. coordinated and contributed to human studies. Z.Z., a gastrointestinal pathologist, curated human specimens and performed histopathological classification and annotation of mouse and human tumors. S.-L.S., T.T., R.R. and S.B. contributed to experimental design, data interpretation and provision of resources. P.M.K.W., Y.Q., and A.C. wrote the manuscript. All authors reviewed and approved the manuscript.

